# Ionara: A fragment-centric framework for generalizable and adaptable mass spectrometry spectrum prediction

**DOI:** 10.64898/2026.12.18.774881

**Authors:** Herbi Yuliantoro, Elias D. Gopen, Amirhossein Zahmatkeshsaredorahi, Bharath Sampath Kumar, Olanrewaju Awoyemi, Benno Weidner, Peng Li

**Affiliations:** Department of Chemistry, Lehigh University, Bethlehem, Pennsylvania 18015, United States; Department of Chemistry, The Pennsylvania State University, University Park, Pennsylvania 16802, United States; Department of Chemistry, West Virginia University, Morgantown, West Virginia 26506, United States

**Author notes:** Corresponding author: Peng Li.

## Abstract

Accurate and generalizable spectral prediction is essential for realizing the potential of mass spectrometry-based proteomics across diverse peptide chemistries and acquisition conditions. Here we introduce Ionara, a fragment-centric prediction framework that conditions fragment-ion intensity prediction on explicit representations of ion identity, theoretical *m/z* and modification context, together with the peptide sequence. Ionara achieves competitive prediction accuracy for human leukocyte antigen (HLA)-bound peptides without HLA-specific training and generalizes across post-translational modifications absent from its training data. To accommodate diverse mass spectrometry platforms, Ionara employs low-rank adaptation (LoRA) to realize parameter-efficient adaptation while retaining most pretrained parameters. Ionara-generated spectral libraries yield the highest precursor and protein-group identification counts among evaluated workflows in 5 of 6 data independent acquisition settings, with study-specific refinement further increasing protein-group identifications by 18.6%. Ionara also improves phosphopeptide identification and phosphosite localization. Extending the pretrained peptide model with glycan structural representations enables accurate N-glycopeptide spectrum prediction and increases glycopeptide-spectrum match identifications by 31.9% through rescoring. Ionara establishes a unified, generalizable, adaptable and extensible framework for spectral prediction, expanding the depth and molecular resolution of mass spectrometry-based proteomics.

---

Spectral libraries are foundations to support peptide identification and quantification in mass spectrometry-based proteomics, particularly data independent acquisition (DIA), by providing reference spectra for candidate precursors [1,2,3,4]. In modern proteomics data workflows, they can be generated empirically from experimental data acquired using data dependent acquisition (DDA) or DIA, and/or constructed through computational prediction from protein sequence databases. Empirical spectral libraries provide experimentally validated reference spectra but are inherently limited to previously observed peptides and acquisition conditions, whereas predicted libraries expand coverage without requiring prior experimental measurement of each candidate peptide [5–7]. Predicted libraries are particularly valuable in applications involving diverse peptide repertoires that are difficult to capture comprehensively through empirical measurements. For example, in immunopeptidomics, human leukocyte antigen (HLA)-bound peptides include diverse non-tryptic sequences, posing challenges for comprehensive empirical library construction [8-10]. Post-translational modifications (PTMs) introduce additional complexity by further expanding the candidate space. Phosphopeptides that differ only in modification site can produce similar fragmentation patterns, requiring predictions accurate enough to capture site-determining fragment ions to support confident phosphosite localization [11,12]. Although predicted libraries offer the capability of identifying peptide candidates lacking experimental reference spectra, their utility ultimately depends on their ability to preserve the differences in fragment-ion patterns needed to distinguish related sequences and modification sites. Thus, the benefits of predicted libraries are closely related to the accuracy of individual spectral predictions.

Machine learning has substantially advanced the accuracy, scalability, and applicability of peptide MS/MS spectrum prediction. Early approaches, such as MS2PIP and pDeep, employed regression models and recurrent neural networks, respectively, to learn fragment-ion intensities from experimental spectra [13–15], while large-scale synthetic peptide resources, notably ProteomeTools, provided extensive training data and systematic characterization of PTM-dependent fragmentation [16,17]. Prosit, DeepMass:Prism, and DeepDIA subsequently demonstrated the utility of proteome-scale spectral prediction for peptide identification and DIA analysis [5,6,18]. Further advances in chemical composition-based PTM encoding, transfer learning, and transformer architectures, as exemplified by pDeep2/3 [19,20], Prosit Transformer [21], AlphaPeptDeep [8], and Prosit-PTM [22], have expanded prediction capabilities across modifications and acquisition conditions. Application-specific models have also been developed to tackle non-tryptic peptides in immunopeptidomics [8–10], phosphopeptide profiling and phosphosite localization [11,12], and glycopeptide fragmentation [23–26], while PredFull, AIomics, and UniSpec have extended spectral prediction beyond conventional backbone fragment ions [27,28,29]. Complementary predictions of retention time (RT) and collision cross section (CCS) [30,31], along with computational frameworks such as Oktoberfest [32] and Koina [33], have facilitated the integration of peptide property prediction into spectral library generation and peptide identification workflows [34,35].

Despite substantial advances, the generalizability and adaptability of existing spectral prediction models remain limited by the chemical diversity and acquisition conditions represented in their training data. Models trained predominantly on tryptic peptides and specific instrument platforms may perform less reliably on non-tryptic sequences or data acquired under different experimental conditions, necessitating model calibration or adaptation [8,14,19,36,37]. Uncommon or previously unseen PTMs, alternative labeling chemistries, and structurally complex analytes, such as glycopeptides and cross-linked peptides, pose additional challenges. Because chemical modifications can alter both fragment-ion masses and relative intensities, the ability to encode an unfamiliar modification does not necessarily ensure accurate prediction of its fragmentation behavior [17,22]. Similarly, glycopeptide fragmentation depends on both peptide sequence and glycan structure [38–40]. In AlphaPeptDeep and Prosit-PTM, peptide and modification information is explicitly encoded, while each output position corresponds to a fixed b or y ion [5,8,22]. Supplying explicit fragment-ion descriptions as inputs offers an alternative way to base intensity prediction on the identity and chemical context of each candidate ion.

Here, we introduce Ionara, a fragment-centric spectral prediction framework that predicts individual fragment-ion intensities from explicit descriptions of the ions and their peptide context. These descriptions encode ion identity, theoretical *m/z*, and the distribution of modifications within the fragment and on the complementary side of the cleavage site. This architectural principle provides a common foundation for model generalization, adaptation, and extension to more complex molecular structures. Because the theoretical *m/z* values and the modification features (mass shift and chemical descriptors) are supplied as separate inputs, a PTM absent from the training data can be described by the features of a chemically related modification (a chemical analog), while retaining the theoretical fragment *m/z* values of the actual modified peptide. This architectural flexibility provides a mechanism for transferring learned fragmentation behavior across chemically related modifications, reducing the dependence of spectral prediction on the molecular chemistries represented during training. We demonstrate Ionara’s generalizability to non-tryptic HLA-bound peptides and diverse PTM chemistries, including previously unseen modifications. We further demonstrate its adaptability across mass spectrometry platforms through low-rank adaptation (LoRA) [41] and selective fine-tuning. Finally, we demonstrate the practical utility of Ionara in DIA proteomics, phosphopeptide identification and phosphosite localization, and glycopeptide identification and structural discrimination.

## Results

### Prediction of MS/MS intensities from explicit fragment-ion descriptions

Ionara is built on the hypothesis that peptide fragmentation can be more effectively modeled by explicitly incorporating fragment-ion identity into intensity prediction. Leading prediction models, including AlphaPeptDeep and Prosit-PTM, encode peptides and their modifications and predict intensities at fixed output positions corresponding to possible b and y ions [5,8,22]. In contrast, Ionara treats each candidate fragment ion as an explicit model input, allowing its properties to guide the extraction of relevant peptide sequence information.

Each fragment is described by its ion series, charge state, cleavage position, length, theoretical *m/z* and modification context, distinguishing modifications retained within the fragment from those on the complementary side of the cleavage site. For example, cleavage after the third residue of HLIPETFGV produces complementary b3+ and y6+ ions with distinct lengths (3 vs. 6 residues) and theoretical *m/z* values (364.2343 vs. 649.3192), despite sharing the same cleavage site (Fig. 1a).

**Fig. 1.**
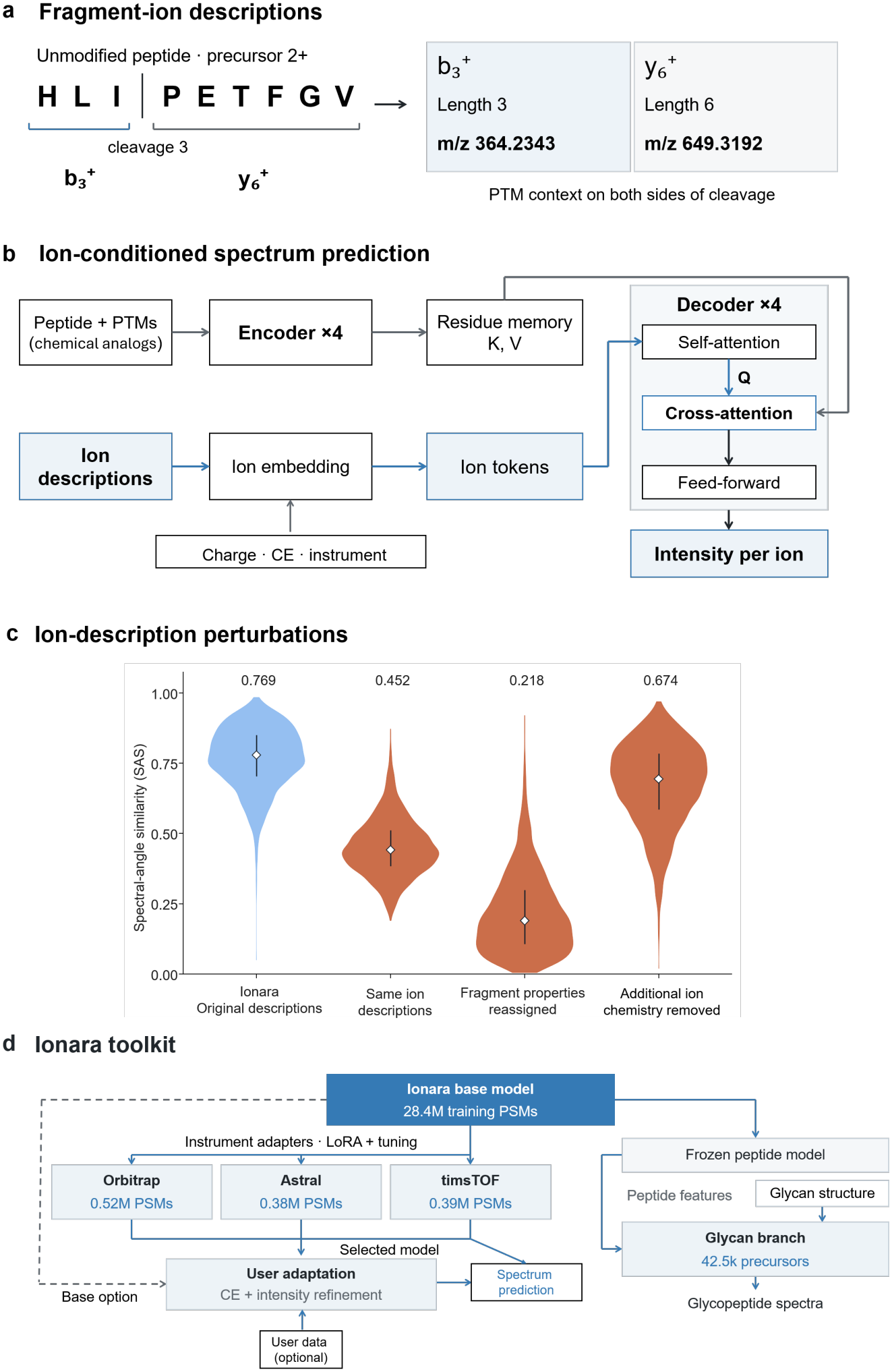
Spectrum prediction from explicit fragment descriptions with Ionara. a) Candidate ions from the same cleavage illustrate differences in fragment length and theoretical m/z. Modification context is encoded on both sides of the cleavage. b) Each candidate ion is related to the encoded peptide sequence to predict its intensity. For unseen PTMs with a suitable analog, the analog supplies the PTM features and the target peptide supplies the fragment m/z values. Q, K and V denote queries, keys and values. c) SAS for 3,613 held-out HLA precursors with original descriptions, identical descriptions within each precursor, reassigned fragment properties or additional ion-chemistry descriptors removed. All conditions use the same trained model without retraining. Numbers show means, white diamonds medians and black bars interquartile ranges. d) Schematic for the complete Ionara toolkit. Instrument adapters can be used directly for spectrum prediction. Optional user refinement starts from either the base or an instrument-adapted model. The glycan branch is built on the pretrained peptide model, which remains fixed. Numbers indicate the training datasets.

Ionara comprises a peptide encoder, fragment embedder, fragment decoder and shared intensity prediction head (Fig. 1b). The encoder uses four transformer layers [42] to generate contextualized representations of peptide residues and modifications. The fragment embedder encodes fragment descriptors and acquisition settings, while four transformer decoder layers integrate peptide information through cross-attention and dependencies among candidate ions through self-attention. A shared prediction head converts each decoded fragment representation into a relative intensity. This architecture is designed to facilitate generalization across ion types, cleavage positions and peptide chemistries.

To assess the contribution of explicit fragment-ion information, we perturbed fragment descriptors for 3,613 held-out HLA peptide precursors while keeping peptide inputs, model weights and collision energy unchanged. Mean spectral-angle similarity (SAS) decreased from 0.769 to 0.452 when all candidate ions within each precursor were assigned identical descriptors, and to 0.218 when the assignment order of cleavage position, length and theoretical *m/z* was reversed (Fig. 1c). Zeroing the 32 additional ion-chemistry features and neutral-loss input while retaining the core fragment descriptors reduced mean SAS to 0.674. These results demonstrate the importance of explicit fragment-ion descriptions and their correct association with peptide sequence information for accurate intensity prediction.

### Extensibility of Ionara

The diversity of mass spectrometry platforms, acquisition settings, and instrument performance, together with the continued introduction of new instrumentation, necessitates prediction models that can be readily adapted without extensive retraining. To address this need, we incorporated low-rank adaptation (LoRA) [41] into Ionara, complemented by selective fine-tuning of model components. LoRA adds a small set of trainable parameters to selected layers, while the original pretrained parameters remain unchanged. To allow greater flexibility during adaptation, we also fine-tune selected parameters in the fragment decoder, the intensity prediction head and the layer that encodes modifications on either side of each cleavage. By retaining most pretrained parameters, this strategy enables efficient adaptation of a common pretrained model to instrument- and acquisition-specific fragmentation characteristics without requiring full-model retraining.

In addition to adaptation to acquisition conditions, Ionara can be extended to accommodate new fragmentation chemistries through its modular architecture. For N-glycopeptides, we introduced a dedicated branch that incorporates glycan structural information while keeping the pretrained peptide model. This branch learns glycopeptide-specific fragmentation patterns, refines peptide-fragment intensity predictions to account for the influence of the attached glycan, and extends the model’s prediction capabilities to glycan-derived fragment ions.

These two strategies provide complementary ways to expand Ionara’s prediction capabilities. Acquisition-specific adaptation adjusts the pretrained model to different experimental conditions, whereas modular extensions enable the model to accommodate new molecular structures and fragmentation pathways. The complete Ionara toolkit is laid out in Fig. 1d. The base model was trained on 28.4 million experimental PSMs, with individual instrument-specific adapters trained on 0.38–0.52 million PSMs each. When experiment-specific measurements are available, users can optionally refine either model through collision energy calibration and learned fragment-ion intensity corrections. Thus, Ionara provides a unified and flexible framework for spectral prediction, enabling direct application of pretrained models, efficient adaptation to new instruments and acquisition conditions, and extension to more complex peptide chemistries.

### Generalization to HLA peptides and unseen PTMs

We first assessed Ionara’s generalizability to HLA peptides, which are typically short and non-tryptic, against Prosit 40 PTM and AlphaPeptDeep. HLA peptides were excluded from training both the Ionara base model and the Orbitrap adapter. All models were evaluated on the same experimental spectra, with collision energies calibrated using PXD056426 spectra sharing no peptide sequences with the holdout set (1,746 precursors; 1,566 unique sequences). Ionara achieved a mean SAS of 0.779, matching AlphaPeptDeep (0.779) and outperforming Prosit 40 PTM (0.746) (Fig. 2a). Ionara performed worse than both comparators for singly charged precursors but achieved the highest mean SAS for triply charged precursors (Extended Data Fig. 1). Adaptation using separate HLA peptide sequences increased mean SAS to 0.812, yielding the highest mean SAS in six of seven peptide-length groups and for doubly and triply charged precursors. For singly charged precursors, adaptation improved mean SAS from 0.618 to 0.723, although performance remained below Prosit 40 PTM (0.758) and AlphaPeptDeep (0.763).

**Fig. 2.**
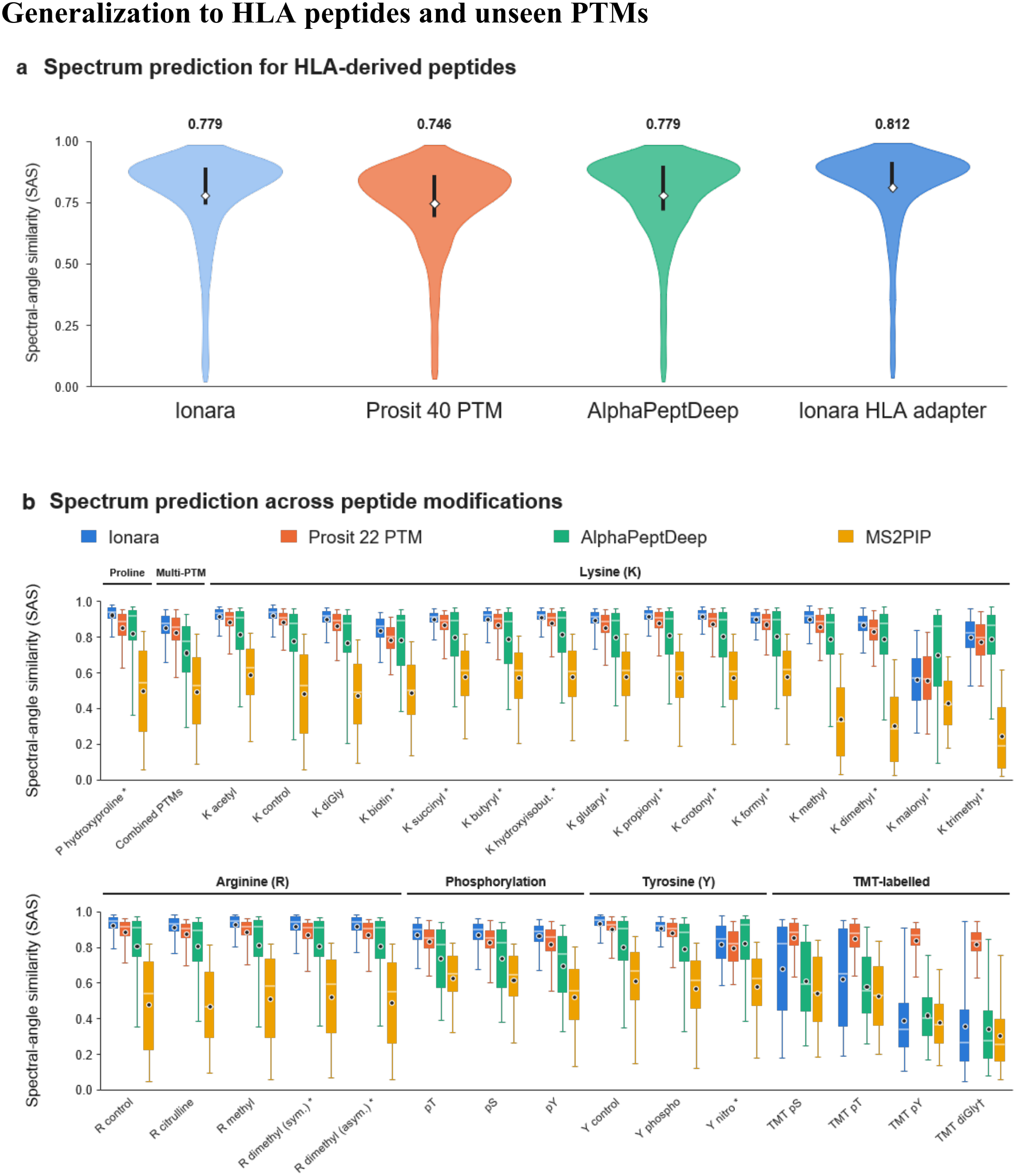
Generalization to HLA peptides and diverse modifications. a) Spectral-angle similarity (SAS) for 1,746 held-out HLA precursors representing 1,566 unique peptide sequences from PXD056426. White diamonds indicate means, and black bars show interquartile ranges. Ionara used the Orbitrap adapter, which was trained without HLA peptides. b) SAS across 32 ProteomeTools benchmark groups. The distributions include all retained spectra in each group. Boxes show the interquartile ranges, whiskers span the 5th to 95th percentiles, asterisks mark unseen PTMs for Ionara. The dagger marks the TMT diGly group, in which Prosit 22 PTM retains only the TMT label at lysines carrying both TMT and the diGly remnant. White lines indicate medians, and black dots indicate means.

We next evaluated generalizability across 32 ProteomeTools benchmark groups, including 10 with PTMs represented in Ionara’s training data, 15 with unseen PTMs, four TMT-labeled groups and three unmodified controls (Fig. 2b). The same pretrained Ionara model was evaluated without fine-tuning against AlphaPeptDeep, Prosit 22 PTM and MS2PIP. For 13 of the 15 unseen PTM groups, Ionara used features of chemically related modifications encountered during training while retaining the theoretical fragment m/z values of the original modified peptides. Where analogs were available, AlphaPeptDeep and Prosit 22 PTM were evaluated with both modifications, reporting the higher mean SAS for each model. Unlike Prosit 22 PTM [22], Ionara was trained exclusively on experimental spectra without TMT-labeled peptides or PTM-specific data augmentation. The full PTM coverage of the comparator training datasets could not be established. Ionara achieved the highest mean SAS in 26 of 32 groups, including 26 of 28 non-TMT groups. AlphaPeptDeep led in the remaining two non-TMT groups, and Prosit 22 PTM led in all four TMT groups.

Because individual benchmark groups also contained peptides without the indicated modification, we further evaluated prediction accuracy using only spectra carrying the target modification in each of the 25 non-TMT PTM groups (Extended Data Fig. 2). Ionara achieved the highest mean SAS in 23 groups, including 13 of 15 groups with PTMs unseen on the specified residues during training (Extended Data Fig. 2). These 15 PTMs corresponded to those reported as unseen in the Prosit-PTM benchmark [22]. The paired 95% confidence interval for Ionara’s lead over the next-best model was entirely above zero in 22 of the 23 groups. For proline hydroxylation, mean SAS values were 0.903, 0.821 and 0.817 for Ionara, AlphaPeptDeep and Prosit 22 PTM, respectively; for lysine succinylation, the corresponding values were 0.899, 0.801 and 0.866.

To quantify the contribution of chemical analogs, we evaluated the same 367,545 spectra from the 15 unseen PTM groups using original and analog features (Supplementary Fig. 1). Group-averaged mean SAS increased from 0.770 to 0.856, with improvements in all 13 groups with available analogs. Across these 13 groups, mean SAS increased from 0.758 to 0.858 for Ionara and from 0.797 to 0.824 for Prosit 22 PTM but decreased from 0.792 to 0.748 for AlphaPeptDeep. Excluding trimethylated lysine, which exhibited the largest improvement, Ionara’s mean gain remained 0.071. Supplementary Fig. 2 illustrates the effect of analog representation on a formylated lysine peptide.

Across the 28 non-TMT groups, Ionara achieved the highest mean SAS in every evaluated precursor-charge, peptide-length and modification-count category (Extended Data Fig. 3a–c), as well as across all five positional intervals for singly modified peptides (Extended Data Fig. 3d). These results demonstrate Ionara’s ability to generalize to HLA peptides and unseen PTMs without domain- or modification-specific fine-tuning, with further improvements enabled by domain-specific adaptation or chemical analog representation.

### Selective instrument adaptation and prediction of library properties

Following training of the base model on synthetic peptide spectra from ProteomeTools, we employed LoRA-based adaptation to extend Ionara to diverse mass spectrometry platforms. This strategy was designed to preserve the fragmentation knowledge acquired during pretraining while accommodating instrument-specific fragmentation characteristics, mitigating potential performance trade-offs associated with joint training on heterogeneous datasets and facilitating adaptation to newly introduced instruments. During adaptation, only 8.8% of the model parameters were trainable, with the remaining pretrained parameters kept fixed (Fig. 3a). Instrument-specific adaptation substantially improved prediction accuracy on test sets held out from the adapter development data, increasing mean SAS from 0.670 to 0.884 for Q Exactive, from 0.774 to 0.838 for Astral, and from 0.493 to 0.747 for timsTOF (Fig. 3b).

**Fig. 3.**
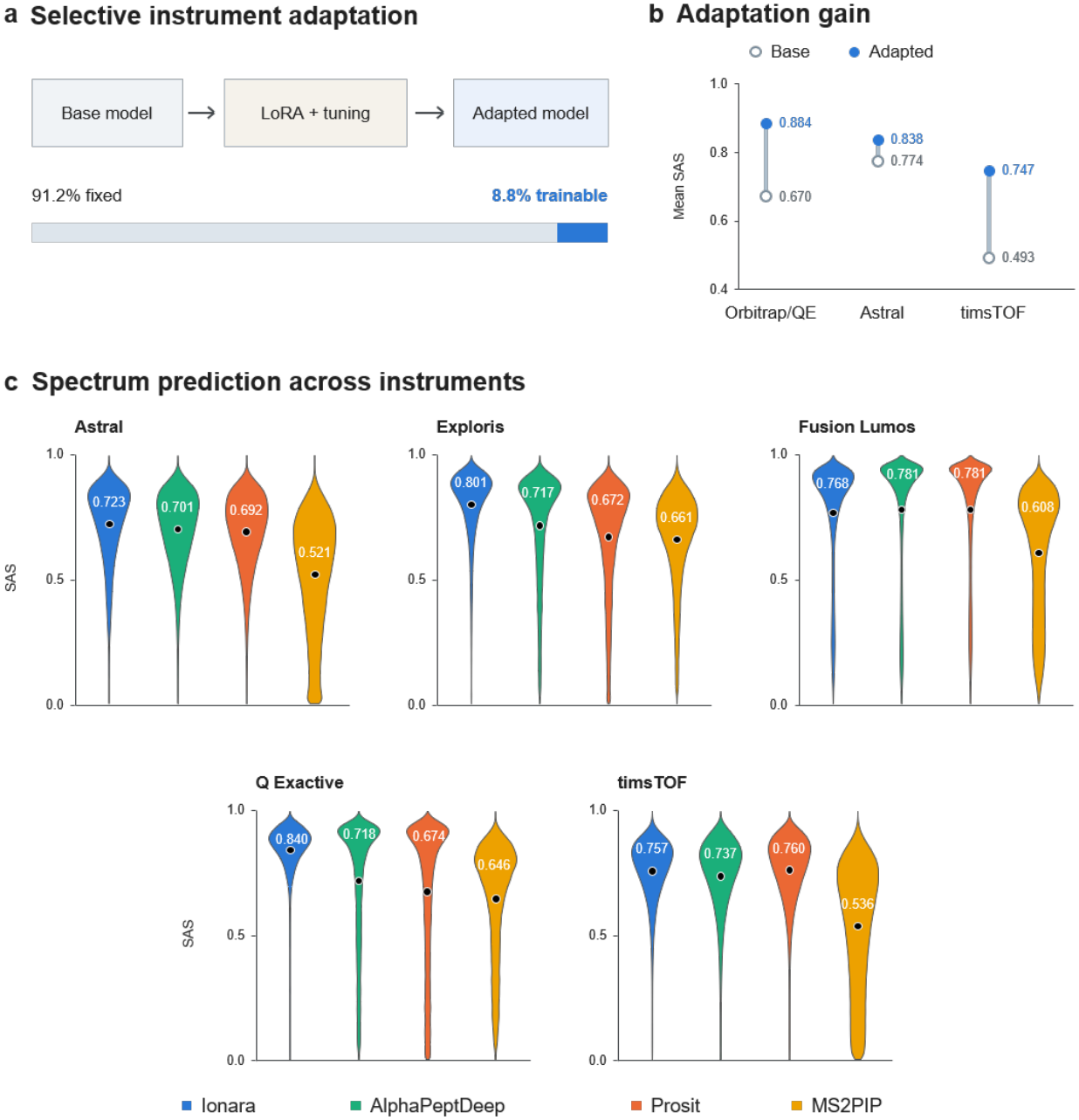
Selective adaptation and spectrum prediction across instruments. a) Ionara adaptation using LoRA and fine-tuning of selected parameters, with 8.8% of parameters configured as trainable. b) Mean SAS before and after adaptation on development test sets (QE, n = 28,974; Astral, n = 20,574; timsTOF, n = 20,005). c) SAS distributions for 1,407,642 peptide-spectrum matches successfully scored by all four predictors across 15 datasets. Black dots and labels indicate means; violin widths are normalized within each distribution.

We subsequently benchmarked Ionara against existing prediction models across 5 mass spectrometry platforms: Astral, Exploris, Fusion Lumos, Q Exactive, and timsTOF. 3 adapters were employed: dedicated adapters for Astral and timsTOF, and a shared Orbitrap adapter for Exploris, Fusion Lumos, and Q Exactive. For each instrument, prediction performance was evaluated using 3 independent datasets comprising 92,000–527,000 PSMs per instrument. AlphaPeptDeep was used with its generic MS/MS model, and MS2PIP with its HCD2021 model for Orbitrap data and its timsTOF2024 model for timsTOF data, across all 5 platforms. For Prosit, we used Prosit 2020 HCD for Astral, Exploris, Fusion Lumos, and Q Exactive, and Prosit 2023 timsTOF for timsTOF. Given the differences in supported PTM chemistries among the models, the comparison was restricted to precursors for which predictions were available from all models, ensuring that differences in peptide and modification coverage did not confound the evaluation of spectral prediction accuracy.

Ionara achieved the highest pooled mean SAS on Astral (0.723), Exploris (0.801), and Q Exactive (0.840), compared with 0.701, 0.717, and 0.718, respectively, for the next-best predictor (Fig. 3c). On timsTOF, Ionara achieved a mean SAS of 0.757, comparable to that of Prosit 2023 timsTOF (0.760). On Fusion Lumos, Ionara achieved a mean SAS of 0.768, slightly below those of Prosit and AlphaPeptDeep (both 0.781). Dataset-level comparisons are presented in Extended Data Fig. 4. Collectively, these results demonstrate that parameter-efficient adaptation enables Ionara to achieve competitive or superior prediction accuracy across diverse mass spectrometry platforms while retaining most of the pretrained model parameters. This modular adaptation strategy provides a practical means of extending spectral prediction to new instrumentation and acquisition conditions without retraining the entire model.

### Predicted spectral libraries improve DIA identification across acquisition settings

Having established Ionara’s generalizability across peptide chemistries and mass spectrometry platforms, we next evaluated its utility in practical proteomics workflows. To enable comprehensive predicted spectral library generation, we integrated Ionara with dedicated models for chromatographic retention time (RT) and collision cross section (CCS) prediction (Extended Data Figs. 5 and 6).

We benchmarked Ionara-generated libraries against those generated using AlphaPeptDeep and Prosit and the DIA-NN library-free workflow [3,5,8] across 5 mass spectrometry platforms: Fusion Lumos, Astral, Exploris 480, Q Exactive Plus and timsTOF. All analyses used DIA-NN (2.6.1) with identical protein sequence databases and digestion rules across workflows within each dataset. The evaluation included human, mouse, Penicillium oxalicum and Plasmodium falciparum samples, allowing for differences in precursor coverage and fragment-ion filtering among workflows.

Ionara yielded the highest mean numbers of identified precursors and protein groups per run in 5 of 6 experimental settings, exceeding the next-best available workflow by 1.3–5.6% and 0.8–4.3%, respectively (Fig. 4a,b). Ionara identified an average of 44,407 precursors and 5,506 protein groups per run on Fusion Lumos and 116,901 precursors and 8,771 protein groups in the mouse timsTOF dataset. On Exploris 480, Ionara yielded fewer identifications than Prosit and the DIA-NN library-free workflow. It should be noted that, owing to limitations in the software implementations, the individual contributions of MS/MS, RT, and CCS predictions could not be fully disentangled across the evaluated methods. These comparisons reflect end-to-end workflow performance rather than fragment-ion intensity prediction alone.

**Fig. 4.**
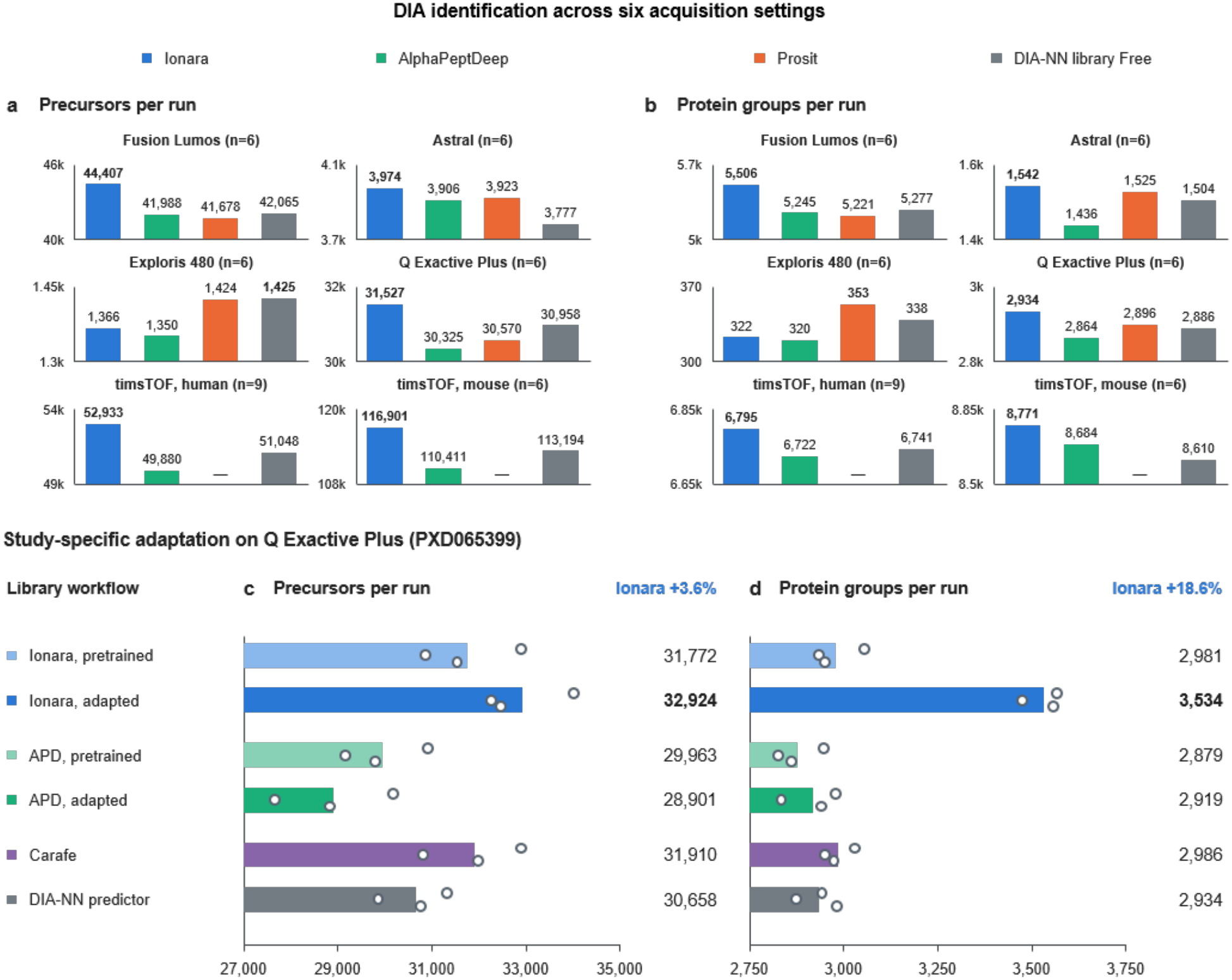
Predicted-library DIA identification and study-specific refinement. Mean precursor (a) and protein-group (b) identifications per run for 6 datasets. The number of acquisitions is given on top of each plot. Dashes indicate unavailable comparisons. Precursor (c) and protein-group (d) identifications for 6 library workflows on 3 evaluation acquisitions from PXD065399. Bars show means and open circles show individual acquisitions. Percentages give the refined Ionara gain relative to its pretrained model. 3 separate acquisitions were used for fitting. The two Ionara libraries share 1,854,579 candidate precursors. Searches used DIA-NN 2.6.1 at a precursor q-value threshold of 0.01. Dataset-level diagnostics and identification overlaps are shown in Supplementary Figs. 3–9. All protein-group counts are as reported by DIA-NN.. DIA-NN groups proteins by gene when the library contains gene names (its own library-free workflow) and by protein isoform otherwise (the external libraries).

To accommodate variations in instrument performance and acquisition conditions, Ionara supports study-specific refinement through collision energy calibration, fragment-ion intensity correction and RT fitting. We evaluated this capability using three Q Exactive Plus DIA acquisitions from PXD065399 for refinement and three independent acquisitions from the same study for evaluation. Both pretrained and refined Ionara libraries contained identical sets of 1,854,579 candidate precursors, with fixed search mass tolerances and match-between-runs disabled. Refinement increased mean precursor identifications from 31,772 to 32,924 (3.6%) and protein-group identifications from 2,981 to 3,534 (18.6%), with improvements in all three evaluation acquisitions (Fig. 4c,d).

We further compared Ionara with AlphaPeptDeep and Carafe [36], which support experiment-specific refinement. Carafe fine-tunes pretrained AlphaPeptDeep fragment-ion intensity and RT predictors using experimental DIA data. Refinement of AlphaPeptDeep increased protein-group identifications from 2,879 to 2,919 but decreased precursor identifications from 29,963 to 28,901. Carafe yielded an average of 31,910 precursors and 2,986 protein groups per run. Refined Ionara exceeded Carafe, the next-best workflow, by 3.2% and 18.4% in precursor and protein-group identifications, respectively, demonstrating the benefits of study-specific refinement without expanding Ionara’s candidate precursor space.

We also measured spectral library generation time from FASTA input to DIA-NN-ready libraries for human and P. falciparum proteomes on a desktop PC (Ryzen 9950X, 64 GB RAM and RTX 4090; Extended Data Fig. 7). Ionara generated the libraries in 12 min 3 s and 4 min 43 s, respectively, comparable to AlphaPeptDeep (12 min 11 s and 4 min 56 s) and faster than Prosit through local Koina (37 min 31 s and 15 min 56 s). These results establish Ionara’s utility for efficient proteome-scale spectral library generation and study-specific optimization of DIA proteomics workflows.

### Ionara improves phosphopeptide rescoring and phosphosite discrimination

We next evaluated Ionara for phosphopeptide identification and phosphosite localization using synthetic phosphoserine peptides with known phosphorylation sites from the iSPI resource (PXD031171) [43]. Two Orbitrap Eclipse acquisitions were used for evaluation and a separate acquisition for calibration and confidence threshold selection. Ionara was evaluated without phosphopeptide-specific adaptation against AlphaPeptDeep and Prosit 40 PTM.

All models were evaluated using identical target–decoy candidates and non-prediction-derived features in matched mokapot rescoring workflows [35]. At 1% PSM-level FDR, Ionara yielded 26,564 phosphopeptide PSMs, a 7.6% increase over SEQUEST XCorr-based rescoring (24,694), compared with 26,307 for AlphaPeptDeep and 25,649 for Prosit 40 PTM (Fig. 5a). Ionara achieved the highest identification counts in both acquisitions and when restricting comparisons to candidates supported by all predictors, and uniquely accepted 318 PSMs (Supplementary Fig. 10). On an Astral dataset, Ionara yielded 260 phosphopeptide PSMs, comparable to AlphaPeptDeep (262) and Prosit 40 PTM (258) (Supplementary Fig. 11).

**Fig. 5.**
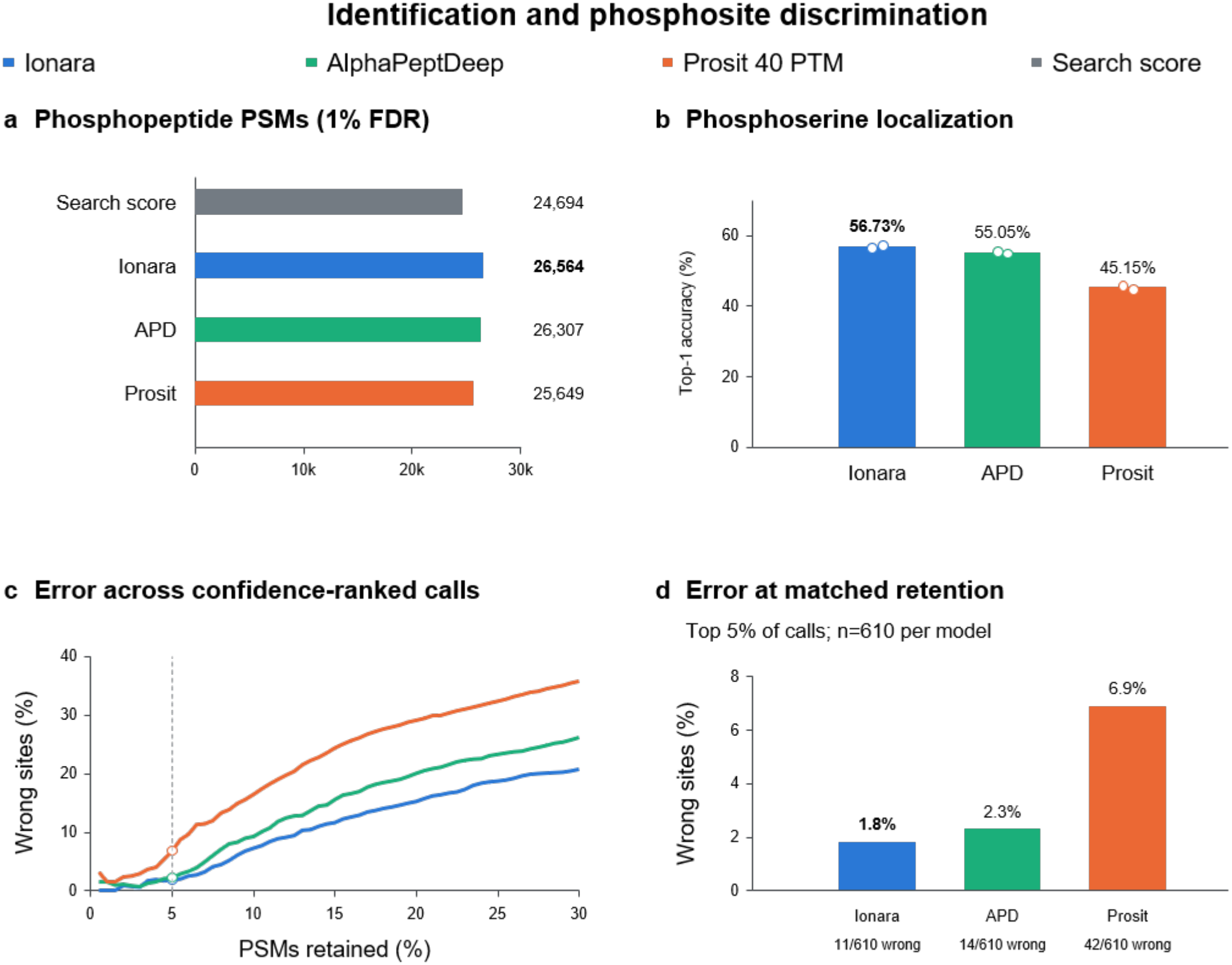
Phosphopeptide identification, localization accuracy and site error. a) Phosphopeptide PSMs accepted at 1% PSM FDR in two PXD031171 acquisitions, using the search score alone or matched mokapot workflows with predicted-spectrum features. b) Phosphoserine localization accuracy on the same 12,198 PSMs. Bars show pooled accuracy. c) Empirical site error as increasing fractions of confidence-ranked calls are retained. Confidence is the difference between the best and second-best candidate spectral-angle similarities; the vertical line marks 5% retention. d) Site error at that same retained fraction. Labels give the observed rates and wrong-site counts. A site assignment was counted as correct when it matched the known site of the synthetic peptide.

To compare localization independently of differences in identification performance, we evaluated 12,198 PSMs with ambiguous phosphorylation sites retained following Ionara-based MS/MS and RT rescoring, using identical candidate phosphoisomers for all predictors. Ionara correctly localized 56.73% of phosphorylation sites, compared with 55.05% for AlphaPeptDeep and 45.15% for Prosit 40 PTM (Fig. 5b). The improvement over AlphaPeptDeep was 1.68 percentage points (95% confidence interval, 0.49–2.88; peptide sequence-clustered bootstrapping). The same performance ranking was observed among PSMs also accepted using the search score alone (Extended Data Fig. 8b).

We further assessed the ability of each model to distinguish confident from ambiguous localization assignments by ranking predictions according to the difference in SAS between the two highest-scoring phosphoisomers (Fig. 5c). Among the top 5% most confident assignments for each model (610 PSMs), Ionara achieved the lowest observed site error (1.8%), compared with 2.3% for AlphaPeptDeep and 6.9% for Prosit 40 PTM (Fig. 5d). Applying an Ionara confidence threshold established on the development dataset for a target site error of 5% yielded observed error rates of 1.8% and 1.6% in the two evaluation acquisitions, retaining 5.6% and 4.8% of ambiguous PSMs, respectively (Extended Data Fig. 8a). Evaluations using additional synthetic phosphoserine, phosphothreonine, and phosphotyrosine datasets [44,45] further supported Ionara’s overall localization performance, although AlphaPeptDeep and Prosit 40 PTM achieved higher accuracy for phosphotyrosine in PXD013210 (Extended Data Fig. 8c,d).

We further assessed the ability of each model to distinguish confident from ambiguous localization assignments by ranking predictions according to the difference in SAS between the two highest-scoring phosphoisomers (Fig. 5c). Ionara achieved the lowest observed site error among the top 5% most confident assignments (610 PSMs): 1.8%, compared with 2.3% for AlphaPeptDeep and 6.9% for Prosit 40 PTM (Fig. 5d). Applying a confidence threshold established on the development dataset for a target site error of 5% yielded observed errors of 1.8% and 1.6% in the two evaluation acquisitions, retaining 5.6% and 4.8% of ambiguous PSMs, respectively (Extended Data Fig. 8a). Evaluations using additional synthetic phosphoserine, phosphothreonine, and phosphotyrosine datasets [44,45] further supported Ionara’s overall localization performance, although AlphaPeptDeep and Prosit 40 PTM achieved higher accuracy for phosphotyrosine in PXD013210 (Extended Data Fig. 8c,d).

These results demonstrate Ionara’s ability to improve phosphopeptide identification and discriminate positional phosphoisomers without phosphopeptide-specific adaptation, extending its utility beyond overall spectral similarity.

### A glycan-structure branch extends Ionara to N-glycopeptide prediction and identification

To demonstrate Ionara’s architectural extensibility, we incorporated a dedicated branch representing the attached N-glycan as a network of connected monosaccharides (Fig. 6a). The pretrained peptide model was kept fixed, while the glycan branch refined peptide b/y-ion intensities and predicted glycan-derived Y ions (peptide ions retaining part of the glycan) and B ions (glycan oxonium ions).

**Fig. 6.**
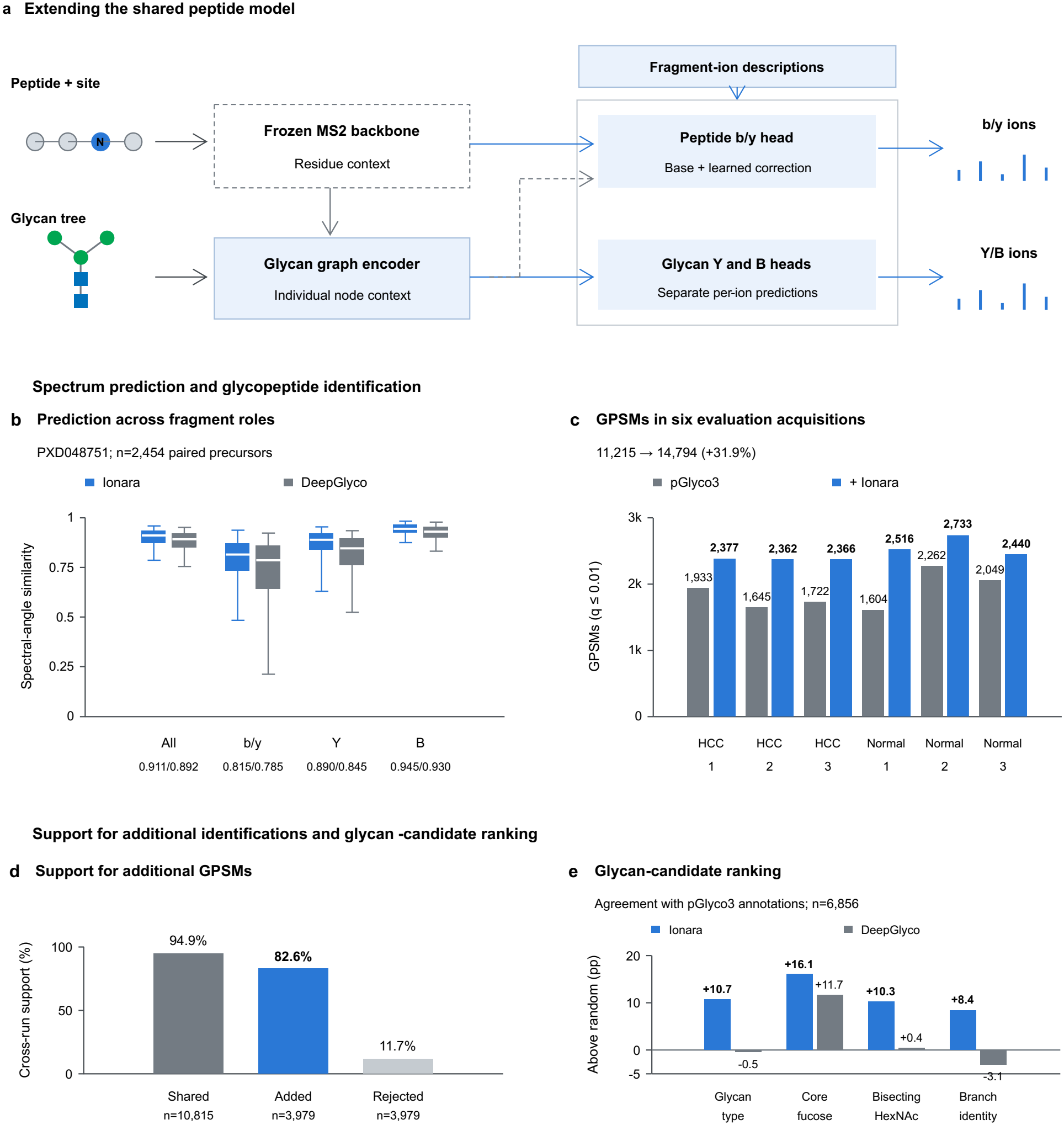
Extending Ionara to glycopeptide prediction and analysis. a) Glycan-structure branch added to the fixed pretrained peptide model. Fragment descriptions are used to predict peptide- and glycan-fragment intensities; peptide-fragment intensities are adjusted by a learned correction to the prediction of the pretrained peptide model. b) SAS distributions on the same 2,454 PXD048751 precursors for Ionara and DeepGlyco. Boxes show interquartile ranges, white lines medians and whiskers the 5th–95th percentiles. c) Accepted glycopeptide-spectrum matches (GPSMs) per acquisition in six leave-one-run-out Percolator evaluations of PXD018208. d) Cross-run corroboration of shared, added and rejected GPSMs, defined by matching peptide, glycan composition and glycosite accepted by the baseline in another acquisition. e) Rank-1 agreement with putative pGlyco3 structural annotations above a per-spectrum random-candidate baseline, across 6,856 spectra. All identification counts use GPSM q ≤ 0.01.

We evaluated 2,454 glycopeptide precursors from PXD048751, which was excluded from training of the glycopeptide branch, comparing Ionara and DeepGlyco [23] using identical sets of annotated fragment ions. Ionara achieved higher median SAS for overall spectra (0.911 versus 0.892), peptide b/y ions (0.815 versus 0.785), glycan Y ions (0.890 versus 0.845) and glycan B ions (0.945 versus 0.930) (Fig. 6b), with higher overall spectral similarity for 70.6% of precursors (Supplementary Fig. 12).

We next assessed whether these predictions could improve glycopeptide identification through spectral prediction-based rescoring. Incorporating four Ionara-derived features into matched pGlyco3–Percolator rescoring workflows [34,39] increased accepted glycopeptide-spectrum matches (GPSMs) from 11,215 to 14,794 at a q-value threshold of 0.01, a net gain of 31.9% across 6 serum acquisitions from PXD018208. Both workflows used identical candidates and baseline features, with the spectral prediction model fixed and Percolator trained independently of each evaluation acquisition. Identification gains were observed in all 6 acquisitions (Fig. 6c). The workflows shared 10,815 accepted GPSMs, with Ionara-based rescoring yielding 3,979 newly accepted and 400 no longer accepted GPSMs. Among newly accepted GPSMs, 82.6% were corroborated by baseline identifications with identical peptide sequence, glycan composition and glycosylation site in another acquisition, compared with 11.7% of an equal number of rejected GPSMs (controls) and 94.9% of shared GPSMs (Fig. 6d). Accepted decoy-to-target ratios remained comparable (0.93% versus 0.94%), and identification gains persisted across multiple q-value thresholds (Extended Data Fig. 9a–c).

To assess glycan structural discrimination, we ranked 37,883 structural candidates associated with 6,856 experimental spectra using Y- and B-ion spectral agreement, with identical candidate sets and scoring criteria for both predictors. Relative to DeepGlyco, Ionara’s top-ranked candidates showed greater agreement with putative pGlyco3 reference annotations for glycan type, core fucosylation, bisecting HexNAc and branch identity (Fig. 6e; Supplementary Fig. 13), exceeding per-spectrum random-candidate baselines by 10.7, 16.1, 10.3 and 8.4 percentage points, respectively. In complementary evaluations of untreated and fucosidase-treated glycopeptide standards [40] (759 and 454 identifications, respectively), Ionara achieved higher overall spectral similarity given the reported glycan structures, although comparisons within smaller core-fucosylated subsets remained inconclusive (Extended Data Fig. 10).

Collectively, these results demonstrate that Ionara’s modular architecture enables extension to structurally complex analytes without retraining the pretrained peptide model, improving glycopeptide spectral prediction and identification while offering potential for glycan structural characterization.

## Discussion

Although deep learning has substantially advanced peptide spectrum prediction, many existing models have been developed around a fixed list of output positions, one for each possible b or y ion. Here, we developed Ionara to address this architectural limitation by making fragment-ion identity an explicit input to the prediction process. Rather than predicting intensities for a fixed set of output positions, Ionara bases intensity prediction on the characteristics of individual fragments and their relationship to the precursor. This fragment-centric architecture provides a common foundation for generalization across peptide chemistries, adaptation to experimental conditions, and extension to structurally more complex analytes.

An important finding of this study is that accurate spectral prediction does not necessarily require extensive training data from every application domain. Although HLA peptides were excluded from its training data, Ionara achieved prediction accuracy comparable to that of AlphaPeptDeep and higher than that of Prosit 40 PTM on the held-out HLA peptides, even though both comparison models had been trained with HLA data.

In Ionara, a chemical analog provides features for predicting fragment intensities, while the theoretical *m/z* values are calculated from the original modified peptide. We hypothesize that Ionara can use what it learned about a related modification because it describes the location of the modified residue relative to each cleavage site. For example, the y_8_^2+^ ion of ASEALLKQLK retains the formylated lysine at position 7. In the spectrum shown in Supplementary Fig. 2, using acetyllysine as the analog reduced the predicted intensity of this ion from 52% to 15% of the base peak, close to the observed 13%, while its theoretical m/z remained unchanged.

Another distinguishing feature of Ionara is its capacity to adapt to diverse mass spectrometry platforms and individual experimental settings. Our results demonstrate that parameter-efficient adaptation of a common pretrained model can achieve competitive or superior prediction accuracy across multiple instrument platforms while retaining most pretrained parameters. In addition, study-specific refinement substantially improved DIA identification depth without expanding the candidate precursor space. These capabilities are particularly relevant to routine proteomics laboratories, where extensive model retraining may be impractical and the optimal prediction model may depend on the characteristics of an individual instrument or experiment.

The phosphosite localization experiments highlight an important distinction between predicting an overall fragmentation pattern and accurately capturing the fragment ions that discriminate between closely related molecular species. Even relatively small differences in the prediction of site-determining ions can influence the distinction between positional phosphoisomers. Ionara’s improved localization performance and reduced error rates among high-confidence assignments suggest that explicit fragment descriptions may be particularly valuable in applications where molecular discrimination, rather than peptide identification alone, is the primary objective.

The extension of Ionara to N-glycopeptides illustrates the broader potential of its fragment-centric architecture. These glycopeptides results suggest that fragmentation knowledge acquired from conventional peptides can be reused when modeling more complex molecular species. More broadly, the separation of precursor descriptions, fragment descriptions, and intensity prediction offers a potential route toward accommodating additional fragmentation chemistries, including those associated with cross-linked peptides, alternative labeling strategies, noncanonical amino acids, and other structurally complex analytes.

## Methods

### Peptide representation and spectrum prediction

Ionara was developed using experimental ProteomeTools spectra [16,17]. A peptide MS/MS model was adapted to different instruments and extended to N-glycopeptides through a glycan-structure branch.

The peptide model predicts singly and doubly charged b and y ions for peptides up to 64 residues. Inputs include the peptide sequence, residue modifications, precursor charge and acquisition conditions. Each fragment is described by its ion series, charge, cleavage position, length, theoretical *m/z* and modifications on either side of the cleavage site. Transformer layers [42] relate these descriptions to the peptide sequence and to the other fragments being predicted. A shared output layer assigns one relative intensity between zero and one to each ion. Observed intensities were normalized to the most intense theoretical b or y ion in each spectrum. Theoretical ions without a matched peak were assigned zero intensity, and ion types not annotated in a dataset were excluded. When a suitable analog was available for an unseen PTM, its mass shift and chemical descriptors were used to encode the residue and to describe modifications on either side of each cleavage. Fragment *m/z* values were calculated from the original sequence, modification identities and sites.

### Model training and selective adaptation

The base model was trained on approximately 28.4 million ProteomeTools Fusion Lumos peptide–spectrum matches (PSMs), with separate validation and test sets. Experimental spectra were used without TMT-labelled data or PTM data augmentation. Training used AdamW [46], and model selection used validation data. The training loss combined three terms, with weights of 1, 0.3 and 0.01: the error in individual ion intensities, the difference in the overall fragmentation pattern and a term that estimates the uncertainty of each predicted intensity. Intensity errors used Smooth L1 loss (β = 0.05), with detected ions given twice the weight of other valid ions. Fragmentation-pattern agreement used angular distance calculated from square-root intensities.

Ionara was implemented in Python using PyTorch. The base MS/MS model was trained with Python 3.12.10, PyTorch 2.11.0 and CUDA 12.8 on a single NVIDIA GeForce RTX 4090. Ionara runs on CPUs and CUDA-enabled GPUs.

Instrument and HLA adaptation used low-rank adaptation (LoRA) [41] together with fine-tuning of selected model components. Most base parameters remained fixed, with 8.8% designated as trainable. Adaptation optimized fragment intensities and spectral agreement, giving greater weight to spectra with more detected fragments.

### Spectral agreement and generalization benchmarks

Predicted and experimental spectra were compared using spectral-angle similarity (SAS), calculated over corresponding valid fragment ions [5]:

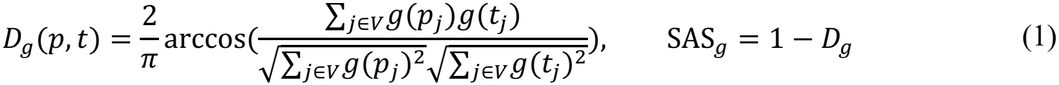

where p and t denote predicted and observed intensities, V is the set of valid ions, and D is angular distance. The function g specifies the intensity transformation. Untransformed intensities were used for the HLA, PTM, instrument and glycopeptide benchmarks, and square-root intensities for phosphopeptide rescoring, localization and the angular term of base-model training. Higher SAS indicates closer spectral agreement.

For the HLA comparison in Fig. 2a and Extended Data Fig. 1, five PXD056426 acquisitions were re-searched with FragPipe with MSBooster (rescoring with predicted spectra and RT) disabled, so that peptide selection did not depend on any spectrum predictor. The holdout comprised 1,746 precursors representing 1,566 unique peptide sequences. We compared Ionara, Prosit 40 PTM, AlphaPeptDeep [8] and the Ionara HLA adapter on the same experimental spectra. Prosit predictions were obtained through Koina [33] using the Prosit 40 PTM model. The HLA adapter was trained using LoRA [41] on 339,688 PSMs from 27 public HLA datasets (197,181 PSMs) and a subset of synthetic ProteomeTools HLA spectra (142,507 PSMs) [10]. Peptide sequences from PXD056426 were excluded from adapter training, and the collision energy of every model was calibrated on subsets of PXD056426 that shared no peptide sequence with the holdout.

The PTM benchmark included 32 groups of synthetic peptides [16,17]. We compared Ionara, AlphaPeptDeep [8], Prosit 22 PTM [22] and MS2PIP HCD2021 on a common set of PSMs. An unseen PTM was defined by the absence of the modification on the specified residue from the Ionara training collection. The same pretrained weights were used across groups. At prediction time, the analog was selected from modifications observed on the same residue and in the same chemical class, either acylation or methylation of a side-chain nitrogen. The modification with the smallest mass shift was used. Results were pooled across acquisition conditions. Fig. 2b includes all retained PSMs, Extended Data Fig. 2 includes only PSMs carrying the modification that defines each group, and Extended Data Fig. 3 groups PSMs by precursor and peptide properties.

### Instrument, retention-time and collision-cross-section evaluation

MS/MS prediction was evaluated on 15 external datasets spanning Fusion Lumos, Astral, Exploris, Q Exactive and timsTOF. The Orbitrap adapter was used for Q Exactive, Exploris and external Fusion Lumos data; Astral and timsTOF used their dedicated adapters, respectively. Comparisons with AlphaPeptDeep, Prosit and MS2PIP [8,14] used the same PSMs successfully scored by all four predictors, totaling 1,407,642 PSMs. For Prosit, we used the 2020 HCD model [10] for Fusion Lumos, Astral, Exploris, and Q Exactive, and the 2023 timsTOF model [37] for timsTOF.

Separate models predicted retention time (RT) and collision cross-section (CCS) from peptide sequence and modification composition, with precursor charge also supplied for CCS. RT predictions were compared with Prosit iRT 40 PTM and DeepLC [22,30] after calibration on unmodified peptides from each run. Accuracy was assessed by mean absolute error (MAE) and the fraction of peptides within specified RT windows. CCS evaluation used external PXD075039 data and a Lys**-**C subset without training-sequence overlap. The Lys**-**C subset was treated as validation because the full collection had been used for model selection. CCS accuracy was assessed by Spearman correlation and MAE. For dia-PASEF libraries, CCS predictions were converted to inverse reduced mobility.

### Predicted-library DIA analysis

MS/MS predictions were combined with RT and, for dia-PASEF, CCS-derived mobility to generate spectral libraries. DIA evaluation covered 6 instrument/sample settings, including Q Exactive Plus, Fusion Lumos, Astral, Exploris and human and mouse timsTOF data. AlphaPeptDeep, Prosit and DIA-NN FASTA-predicted libraries were included where available [3,5,8]. Workflows shared the protein database and digestion limits within each dataset, although modification support, precursor coverage and fragment filtering could differ. DIA-NN 2.6.1 searches used precursor q ≤ 0.01. Per-run precursor and protein-group counts were taken from the DIA-NN statistics output for each run.

Study-specific refinement used three DIA acquisitions from PXD065399 for fitting and three held-out acquisitions from the same study for evaluation. Collision energy was calibrated on the fitting data. A small correction model trained on the fitting data adjusted the MS/MS predictions of the fixed pretrained model, and the RT model was fine-tuned on the same data. Pretrained and refined Ionara libraries contained the same 1,854,579 candidate precursors. Final searches used fixed mass tolerances without reanalysis or match-between-runs.

### Phosphopeptide rescoring and site localization

The principal benchmark used synthetic iSPI phosphoserine spectra from PXD031171 [43], with separate development and evaluation acquisitions. Deposited SEQUEST results supplied target–decoy candidates and XCorr scores. Ionara, AlphaPeptDeep and Prosit 40 PTM evaluated the same candidates using b/y ions of charges 1–2 matched within 20 ppm. Matched mokapot workflows [35] combined XCorr, square-root SAS, matched-fragment count and fraction, and explained peak intensity. Three-fold rescoring accepted target PSMs at q ≤ 0.01. Candidates that a predictor could not score were assigned an SAS of zero in the analysis of all candidates, and candidates scored by all predictors were also analyzed separately. Synthetic reference sites were excluded from fitting.

Localization compared the same possible phosphorylation-site assignments for 12,198 ambiguous PSMs, keeping peptide sequence, charge, other modifications and phosphorylation count fixed. These PSMs were accepted after rescoring with Ionara MS/MS and RT features; PSMs accepted with the search score alone were analyzed as a sensitivity check. The candidate with the highest square-root SAS defined the assignment, and its score difference from the next-best candidate defined confidence. Site error was the fraction of retained calls inconsistent with known synthetic sites. Confidence was assessed in the top 5% of calls and using a development-set cutoff selected to limit site error, then applied unchanged to evaluation data.

### Glycopeptide prediction, rescoring and candidate ranking

A dedicated branch extended the peptide model to N-glycopeptides while keeping the peptide model fixed. The branch represented each glycan as a tree of connected monosaccharides and combined this structure with the peptide sequence and attachment site. It adjusted peptide-fragment predictions for the attached glycan and predicted glycan Y and B ions. Training used 42,471 precursors from six collections, with 4,717 validation precursors. Training and validation sets contained different combinations of peptide sequence, glycan structure and attachment site. The objective combined intensity errors with spectral agreement for the full spectrum and individual fragment classes, excluding unavailable targets.

Spectrum prediction was compared with DeepGlyco [23] on 2,454 PXD048751 precursors using matched peptide sequences, charges, glycosylation sites, structures and fragment ions. This dataset was excluded from branch training. Rescoring used six PXD018208 serum acquisitions and the same pGlyco3 target–decoy candidates [39]. Angular distances for the whole spectrum and for glycan Y and B ions, which depend on glycan structure, together with the number and fraction of matched fragments, were added to the pGlyco3 features. Percolator [34] was trained on five acquisitions and evaluated on the sixth at q ≤ 0.01, without refitting the spectrum predictor.

Glycan candidates were ranked by the agreement of predicted Y and B ions with the experimental spectrum, using the same supplied candidates for both models. Rankings were compared with putative reference annotations and random candidate selection. Enzyme-treated PXD025859 samples [40] tested prediction for the reported structures. Some peptide–glycan combinations also occurred in Ionara’s training or validation data, so the analysis assessed prediction for supplied structures rather than independent structure identification.

### Statistical analysis

Paired HLA and phosphosite comparisons used 10,000 bootstrap resamples grouped by peptide sequence to calculate 95% confidence intervals. Comparisons of untreated and fucosidase-treated standards used paired confidence intervals reflecting variation among identifications. Counts of datasets with the highest mean SAS were descriptive rankings. For PTMs, we also estimated paired 95% intervals for the difference in mean SAS between the two leading models and for the effect of the analog within Ionara. We resampled modified peptide sequences with replacement 2,000 times, retaining all spectra of each sampled peptide. We counted a comparison as unresolved if its interval included zero。

## Data availability

All mass spectrometry data analyzed in this study are publicly available from ProteomeXchange. ProteomeTools spectra were obtained from the PROSPECT PTMs releases on Zenodo (doi:10.5281/zenodo.11477731) and Hugging Face (doi:10.57967/hf/3379). The numerical source data for all figures and the scripts used to generate them are available at Zenodo (doi:10.5281/zenodo.25251224).

## Code availability

Ionara is proprietary software, and the source code is not publicly available. An academic version of Ionara will be available free of charge for non-commercial academic research. During peer review, editors and reviewers can download and use a preview version of Ionara via a secured link. Access to features not included in the academic version can be requested from the corresponding author. The scripts used for data analysis and figure generation, together with the numerical source data, are available at Zenodo (doi:10.5281/zenodo.25251224).

## AI/LLM statement

We used AI tools to support specific tasks during the development of Ionara and the preparation of this manuscript. We used Codex and ChatGPT (OpenAI) to refine the wording and improve the readability of the manuscript. We used Claude (Anthropic) to assist with writing code, identifying and troubleshooting software bugs, and developing scripts for data curation. These tools also helped us write code for visualizing the study data. We reviewed their suggestions and decided which to incorporate into the code and manuscript. No images were generated using AI. Authors take full responsibility for the integrity of the work and the content of the final manuscript.

## Acknowledgements

Portions of this research were conducted on Lehigh University’s Research Computing infrastructure partially supported by NSF Award 2019035.

## Funding

This work was supported in part by Lehigh University Start-up fund and National Science Foundation (ECCS-2539445).

## Author contributions

H.Y. and P.L. conceived the study. H.Y. designed and implemented Ionara, curated the training data, and developed the instrument and HLA adapters, the retention-time, collision cross-section and glycopeptide models, and the spectral library workflows. H.Y. designed and performed the computational experiments and benchmarks, analyzed the data, prepared the figures and wrote the original draft. E.D.G. collected and curated public datasets, contributed to adapter training and performed DIA-NN analyses. A.Z., B.S.K., O.A. and B.W. helped obtain datasets and provided research resources. P.L. supervised the research, guided the study design, provided computational resources, contributed to writing and edited the manuscript, and secured funding. All authors reviewed and approved the final manuscript.

## Competing interests

H.Y. and P.L. filed a provisional patent on the Ionara method.

