## Extended figure for "Ionara: A fragment-centric framework for generalizable and adaptable mass spectrometry spectrum prediction"

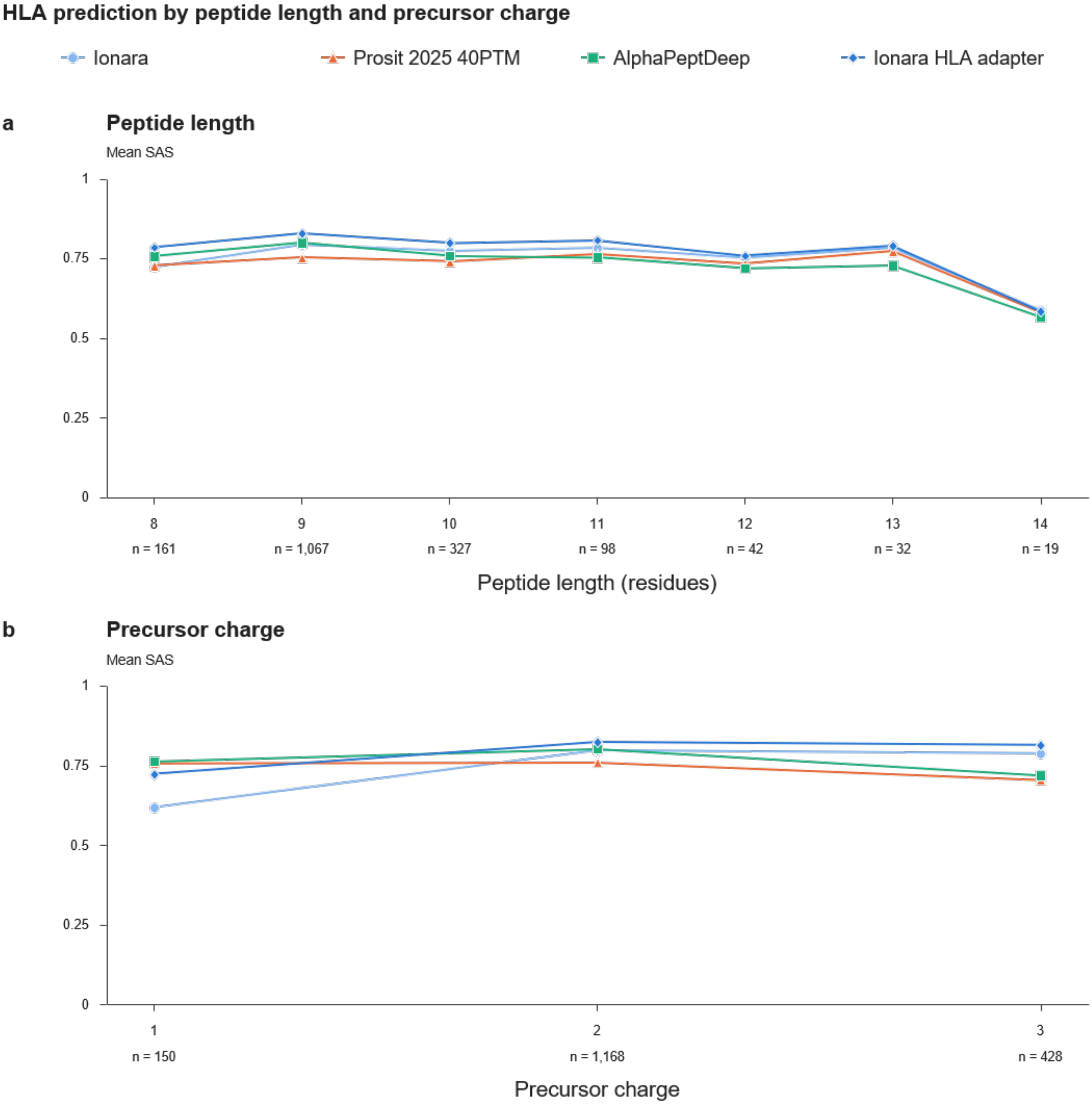


**Extended Data Fig. 1 | HLA spectrum prediction by peptide length and precursor charge.** Mean SAS for Ionara with the Orbitrap adapter, Prosit 40 PTM, AlphaPeptDeep and the Ionara HLA adapter by peptide length (a) and precursor charge (b). Both panels use the same 1,746 held-out precursors from PXD056426 as Fig. 2a. All four model configurations were evaluated on the same experimental spectra. The Ionara HLA adapter was trained on a separate collection of HLA peptides, with the test-set peptide sequences excluded from training. The values below the categories give precursor counts.

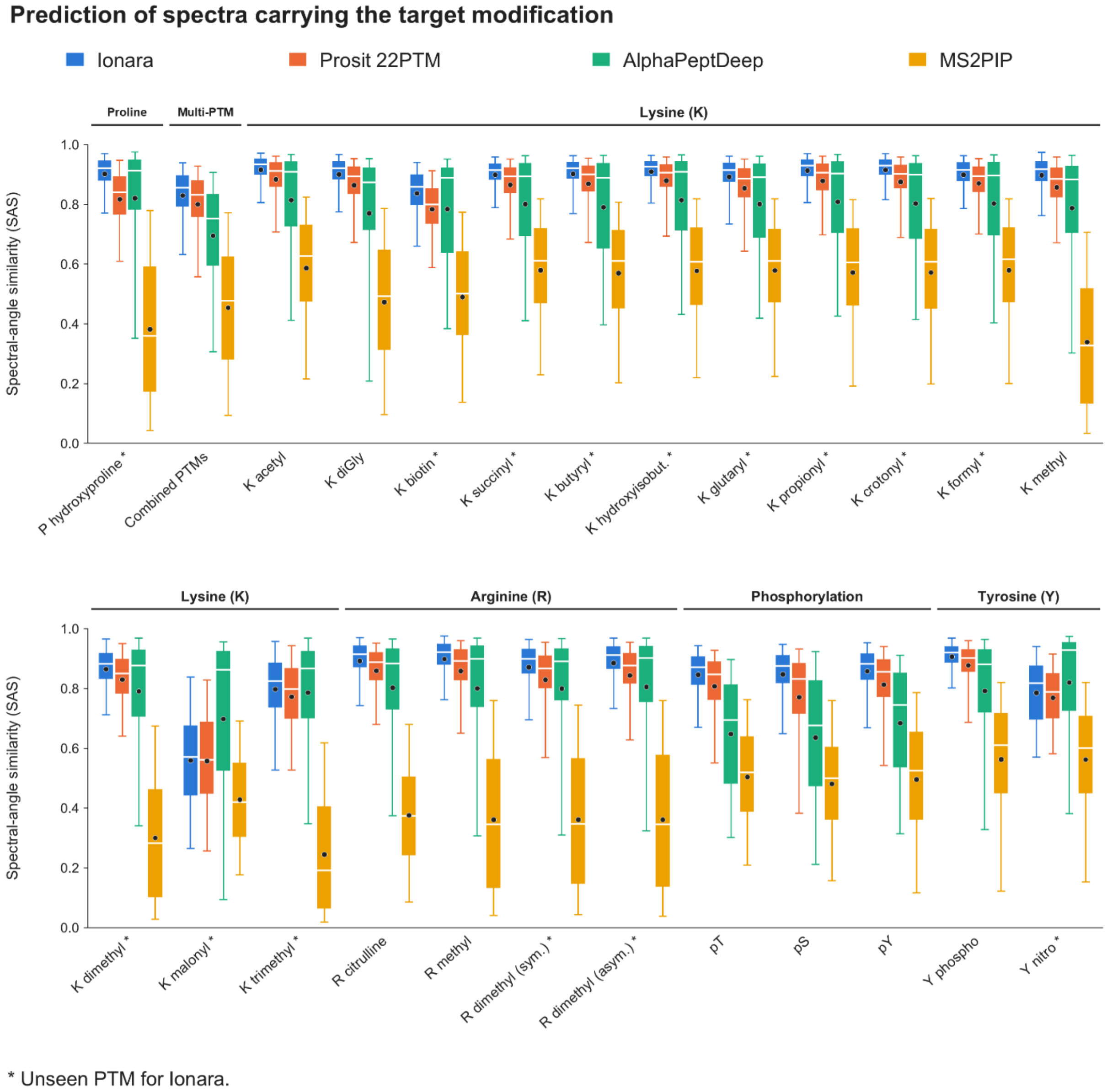


**Extended Data Fig. 2 | Spectrum prediction for peptides carrying the target modification.** SAS of Ionara, Prosit 22 PTM, AlphaPeptDeep and MS2PIP in the 25 non-TMT PTM groups. Only spectra of peptides carrying the modification that defines each group were included (711,999 PSMs, pooled across acquisition conditions), and all four predictors were scored on the same spectra. Asterisks mark the 15 groups whose PTMs were absent from the Ionara training data. Ionara used a chemical analog in 13 PTMs, while the results of Prosit 22 PTM and AlphaPeptDeep are shown in their best condition, whether obtained with the original PTM or the analog (Supplementary Table 1). MS2PIP used the original modification in all groups. The combined group contains peptides carrying at least two different target modifications. Boxes show the interquartile range, whiskers the 5th to 95th percentiles, white lines the medians and black dots the means.

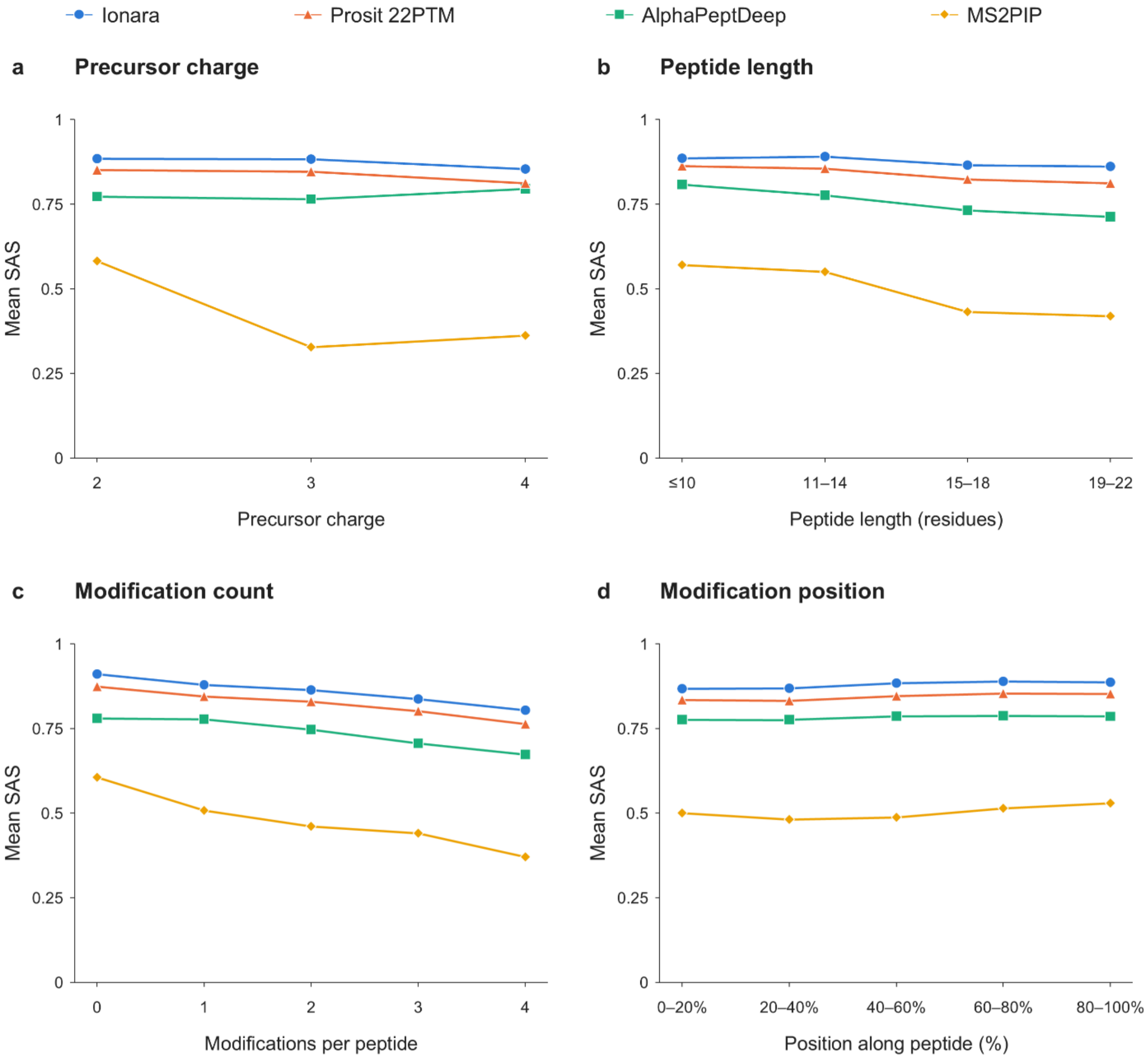


**Extended Data Fig. 3 | Spectrum prediction by precursor and peptide properties.** Mean SAS by precursor charge (a), peptide length (b), number of modifications, including fixed modifications (c), and relative position of the modification, calculated as the modified residue’s index divided by peptide length (d). Panels a–c include about 1.12 million spectra from the 28 non-TMT groups, including the three unmodified controls; panel d includes spectra from 24 groups, using only peptides with the target modification at one site. All four predictors were scored on the same spectra with the same inputs as in Fig. 2b, and each category contains at least 2,000 spectra.

| | Ionara | AlphaPeptDeep | Prosit | MS2PIP |
| --- | --- | --- | --- | --- |
| **Fusion Lumos** | | | | |
| PXD073251 | 0.869 | **0.899** | 0.891 | 0.668 |
| PXD073890 | **0.748** | 0.693 | 0.711 | 0.629 |
| PXD074631 | **0.468** | 0.431 | 0.455 | 0.428 |
| **Astral** | | | | |
| PXD049028 | **0.725** | 0.699 | 0.690 | 0.498 |
| PXD061135 | **0.766** | 0.766 | 0.752 | 0.691 |
| PXD061855 | 0.434 | 0.431 | **0.435** | 0.403 |
| **Exploris** | | | | |
| PXD061438 | **0.818** | 0.711 | 0.667 | 0.653 |
| PXD075330 | 0.722 | **0.744** | 0.696 | 0.693 |
| PXD077760 | **0.764** | 0.754 | 0.703 | 0.678 |
| **Q Exactive** | | | | |
| PXD075167 | 0.413 | **0.429** | 0.421 | 0.418 |
| PXD078382 | **0.821** | 0.804 | 0.782 | 0.731 |
| PXD079577 | **0.852** | 0.724 | 0.679 | 0.650 |
| **timsTOF** | | | | |
| PXD069251 | **0.793** | 0.770 | 0.787 | 0.569 |
| PXD074164 | 0.714 | 0.732 | **0.765** | 0.657 |
| PXD074176 | 0.698 | 0.681 | **0.715** | 0.479 |

Mean SAS 0.3 0.5 0.7 0.9

**Extended Data Fig. 4 | Spectrum prediction in individual datasets.** Mean SAS for 15 external datasets spanning five instrument types. Within each dataset, all four predictors were evaluated on the same PSMs. Bold values mark the highest mean before rounding. Dataset accessions and Ionara adapter assignments are listed in Supplementary Table 3. Comparator versions are described in Supplementary Note 2.

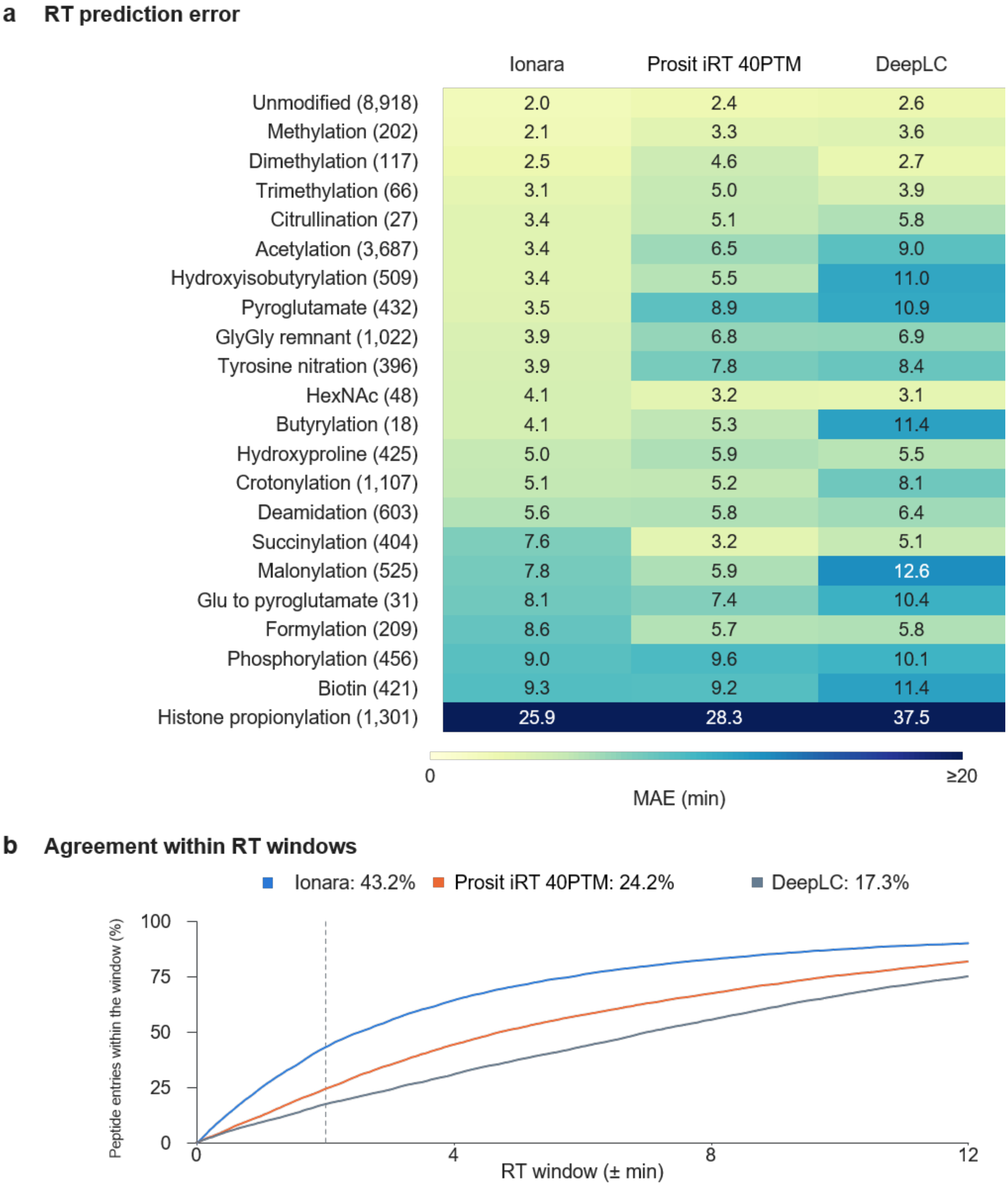

**a RT prediction error**

| | Ionara | Prosit iRT 40PTM | DeepLC |
| --- | --- | --- | --- |
| Unmodified (8,918) | 2.0 | 2.4 | 2.6 |
| Methylation (202) | 2.1 | 3.3 | 3.6 |
| Dimethylation (117) | 2.5 | 4.6 | 2.7 |
| Trimethylation (66) | 3.1 | 5.0 | 3.9 |
| Citrullination (27) | 3.4 | 5.1 | 5.8 |
| Acetylation (3,687) | 3.4 | 6.5 | 9.0 |
| Hydroxyisobutyrylation (509) | 3.4 | 5.5 | 11.0 |
| Pyroglutamate (432) | 3.5 | 8.9 | 10.9 |
| GlyGly remnant (1,022) | 3.9 | 6.8 | 6.9 |
| Tyrosine nitration (396) | 3.9 | 7.8 | 8.4 |
| HexNAc (48) | 4.1 | 3.2 | 3.1 |
| Butyrylation (18) | 4.1 | 5.3 | 11.4 |
| Hydroxyproline (425) | 5.0 | 5.9 | 5.5 |
| Crotonylation (1,107) | 5.1 | 5.2 | 8.1 |
| Deamidation (603) | 5.6 | 5.8 | 6.4 |
| Succinylation (404) | 7.6 | 3.2 | 5.1 |
| Malonylation (525) | 7.8 | 5.9 | 12.6 |
| Glu to pyroglutamate (31) | 8.1 | 7.4 | 10.4 |
| Formylation (209) | 8.6 | 5.7 | 5.8 |
| Phosphorylation (456) | 9.0 | 9.6 | 10.1 |
| Biotin (421) | 9.3 | 9.2 | 11.4 |
| Histone propionylation (1,301) | 25.9 | 28.3 | 37.5 |



**Extended Data Fig. 5 | Retention-time prediction.** a) Mean absolute RT error after calibration within each run. Numbers give the peptides evaluated in each group. b) Fraction of peptide entries whose predicted RT falls within each time window of the observed RT, for 10,705 entries from 20 modification classes; a peptide carrying two modifications contributes one entry to each class. The dashed line marks ±2 min, and the legend gives the percentage within ±2 min for each predictor.

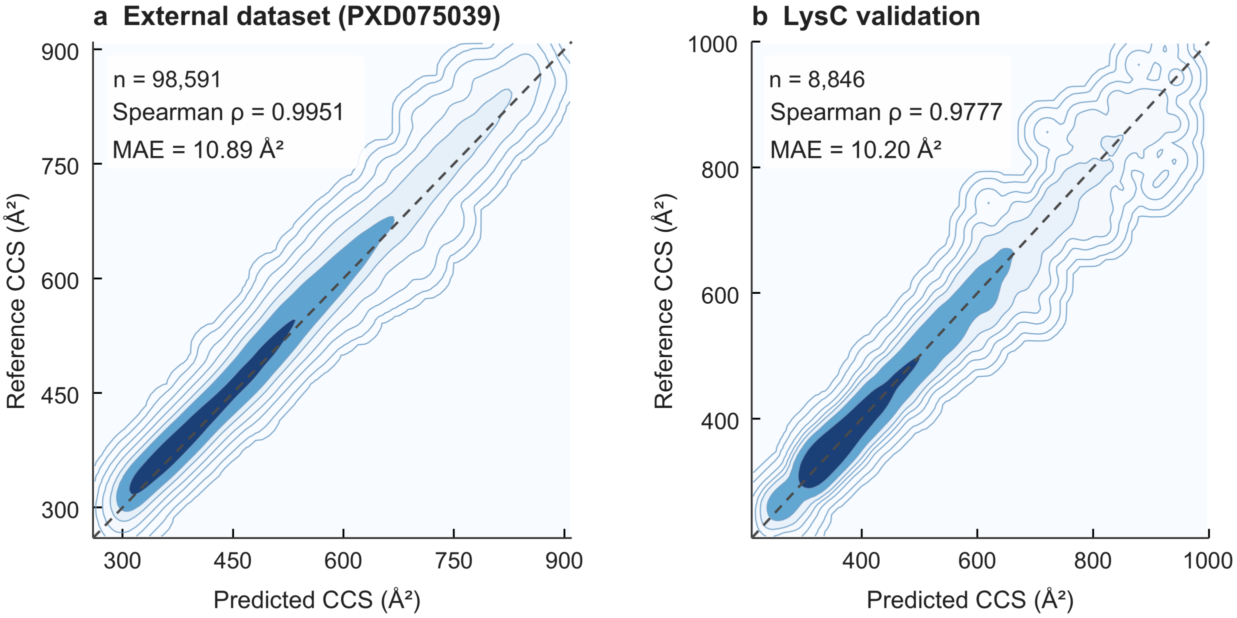


**Extended Data Fig. 6 | Collision cross-section prediction.** a) Predicted and reference CCS values for an external dataset (PXD075039; n = 98,591). b) Predicted and reference CCS values for a Lys-C validation subset whose peptide sequences were absent from CCS training (n = 8,846). The dashed line marks equality between predicted and reference values. Each panel reports Spearman correlation and mean absolute error (MAE).

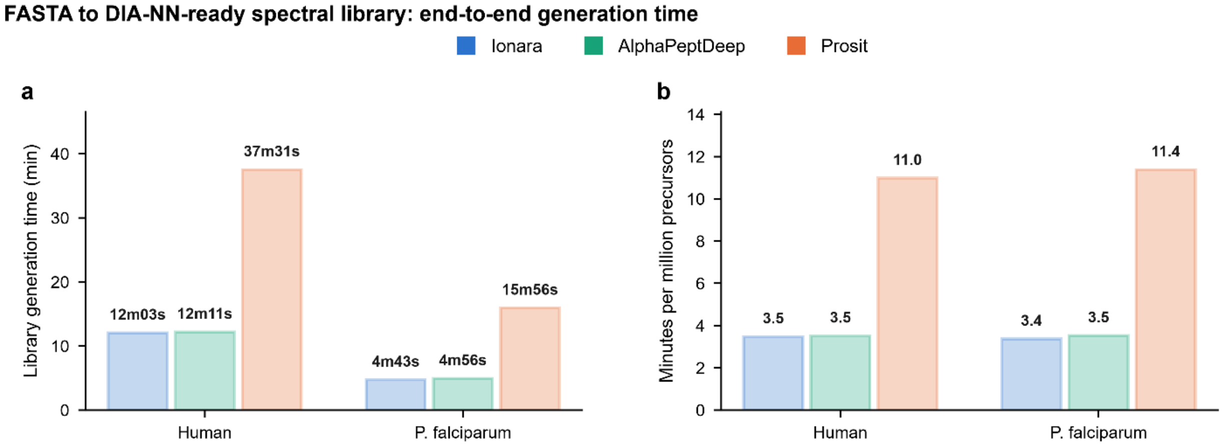


**Extended Data Fig. 7 | Spectral library generation time.** a) Total time to build a DIA-NN-ready spectral library, starting from a FASTA file. b) The same time per million precursors processed. For the human library (timsTOF settings), Ionara and AlphaPeptDeep each processed 3,467,964 precursors, and Prosit processed 3,416,379. For the *P. falciparum* library (Q Exactive settings), Ionara and AlphaPeptDeep each processed 1,399,734 precursors, and Prosit processed 1,399,733. Prosit times include prediction on a local Koina server.

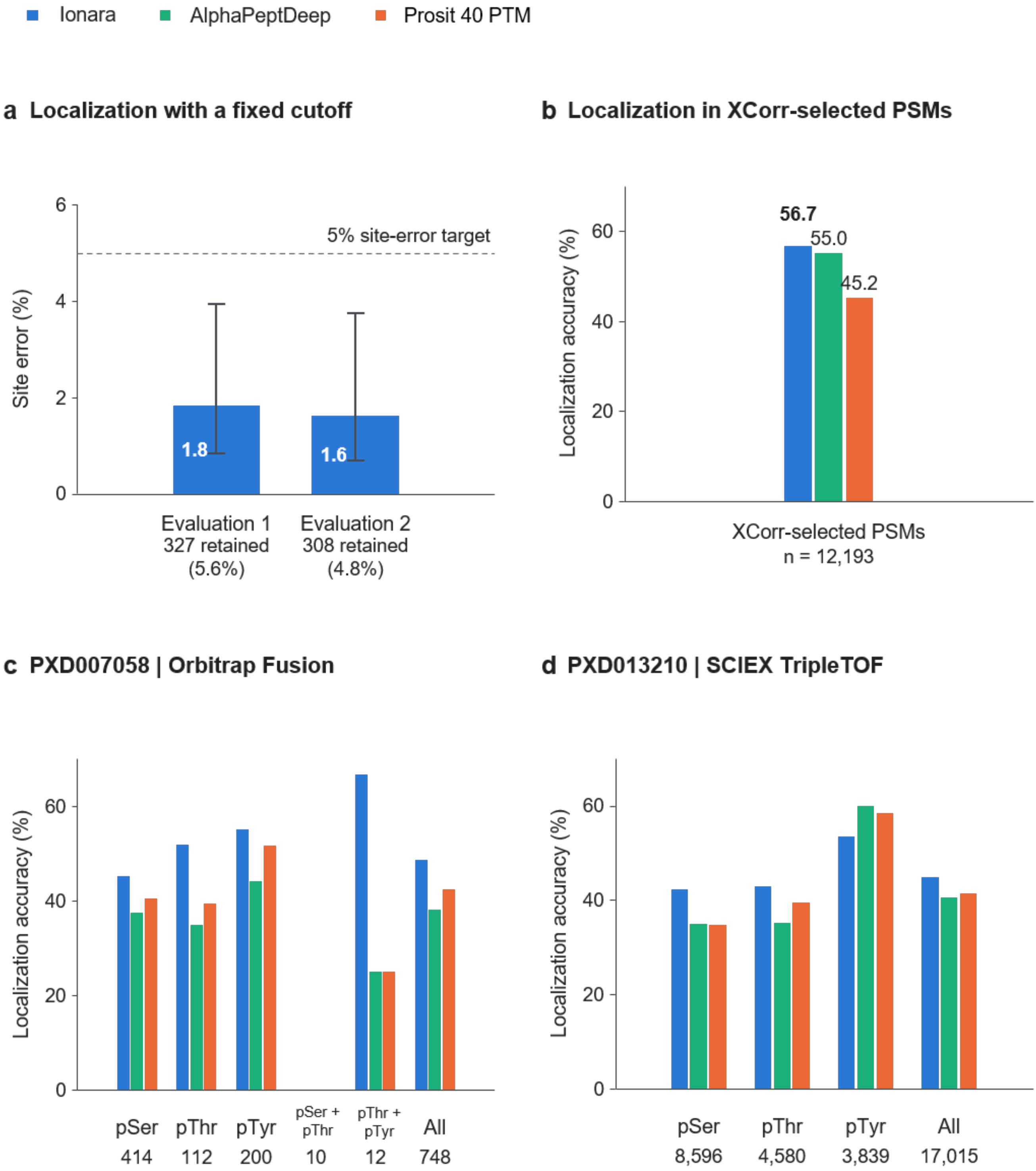


**Extended Data Fig. 8 | Phosphosite localization and confidence.** a) Fraction of incorrect site assignments among those kept after a confidence cutoff. Whiskers show 95% Wilson intervals, and the dashed line marks a 5% error rate. b) Localization accuracy for the 12,193 PSMs accepted using the SEQUEST XCorr score alone. c, d) Localization accuracy for each residue type at the true phosphorylation site in PXD007058 (c) and PXD013210 (d). Numbers below the categories give PSM counts. The pSer + pThr group in c contains ten spectra of one doubly phosphorylated peptide, for which no predictor ranked the correct pair of sites first.

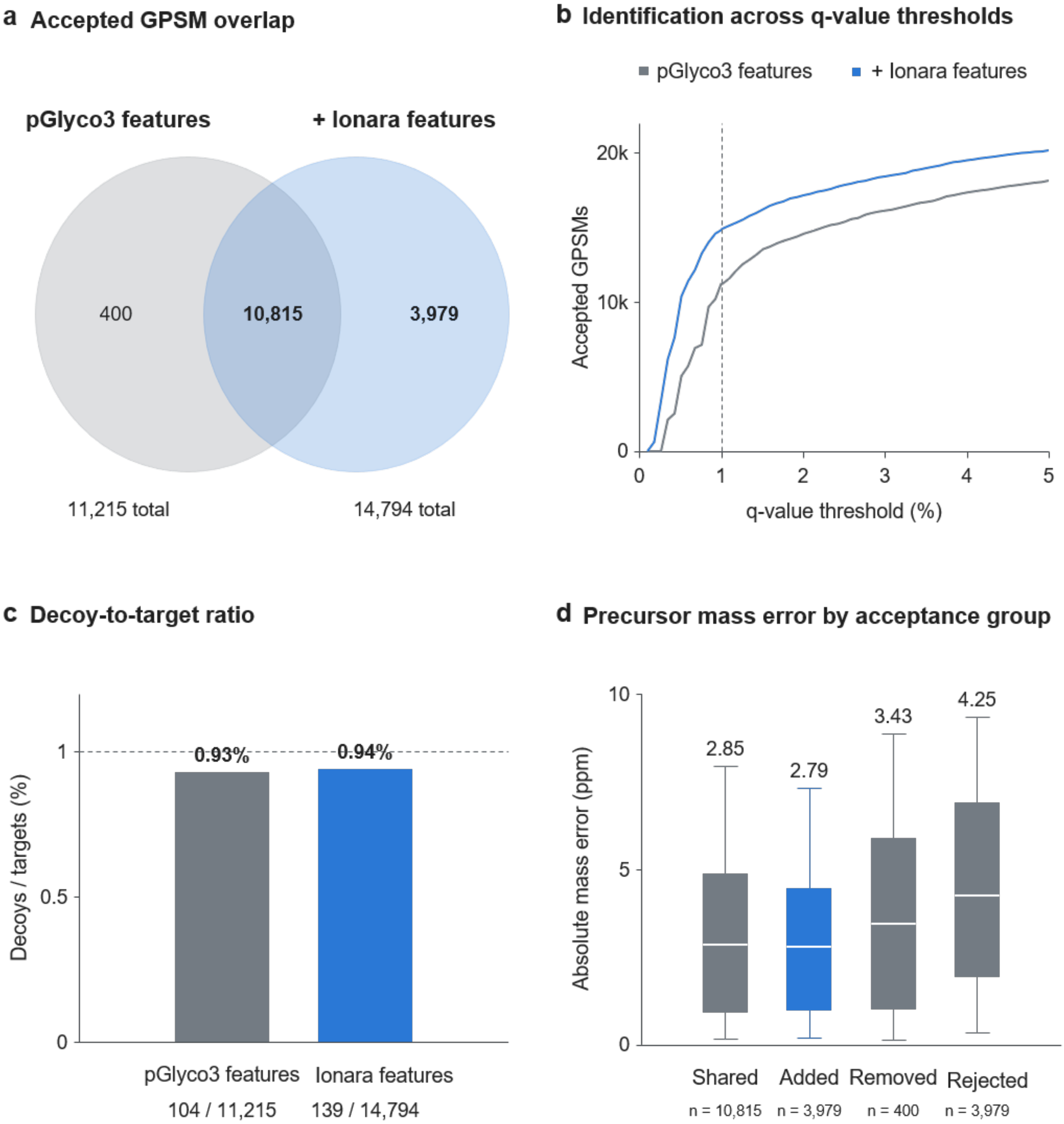


**Extended Data Fig. 9 | Controls for glycopeptide rescoring.** a) Overlap of glycopeptide-spectrum matches (GPSMs) accepted by two Percolator runs, one with pGlyco3 features only and one with Ionara features added. Circle sizes are not to scale. b) Number of accepted GPSMs at different q-value cutoffs, summed over six acquisitions. c) Ratio of accepted decoys to accepted targets at $q \leq 0.01$. d) Absolute precursor mass error in each acceptance group. Boxes show the interquartile range and whiskers the 5th to 95th percentiles.

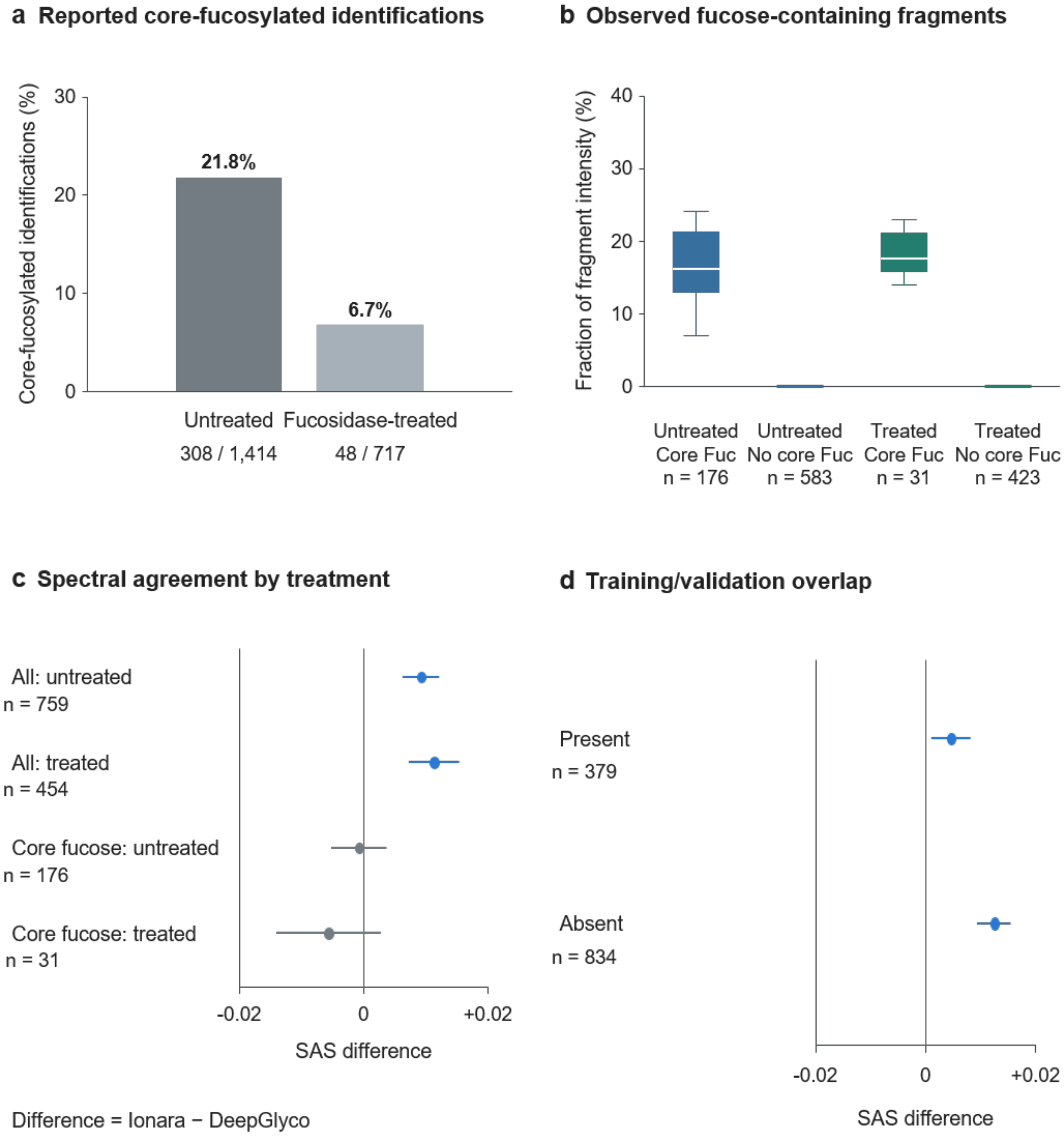


**Extended Data Fig. 10 | Spectrum prediction for enzyme-treated glycopeptides.** a) Proportion of identifications annotated as core fucosylated in untreated and fucosidase-treated samples; counts are shown below the bars. b) Fraction of observed fragment intensity from fucose-containing fragments; counts are shown below the categories. c) Paired difference in SAS between Ionara and DeepGlyco for all identifications and for the core-fucosylated subsets. d) The same paired difference, split by whether the peptide and glycan structure appeared together in training or validation (379 of 1,213 identifications). Both models received the reported glycan structures. Intervals are paired confidence intervals calculated across identifications.
